# Identification of *NEU1* and *KDSR* as glucosylceramidase modifiers by optical pooled CRISPR screening

**DOI:** 10.64898/2026.12.18.775366

**Authors:** Luke Funk, Naomi Fisher, Hamid Esmaeili, Kyla Berry, Morgan Whelchel, Stephanie Dinh, Andrew Dervan, Ellen Sidransky, Ian Peikon, Ben Logsdon, Yu Chen

**Author notes:** contributed equally (Naomi Fisher, Hamid Esmaeili). contributed equal (Ellen Sidransky, Ian Peikon, Ben Logsdon, Yu Chen).

## Abstract

Glucosylceramidase (GCase) is a lysosomal hydrolase implicated in two distinct disease contexts: biallelic mutations in its coding gene, *GBA1*, cause the lysosomal storage disease Gaucher disease (GD), while *GBA1* variants are also a common genetic risk factor for Parkinson disease (PD). However, genotype-phenotype correlations in GD are variable, and PD penetrance among variant carriers is incomplete. Despite considerable research, the mechanisms underlying GD clinical heterogeneity, PD pathogenesis, and PD penetrance remain unclear. Here, we developed an image-based pooled genetic screening approach to identify modifiers of GCase, employing immunofluorescence detection of mature lysosomal GCase as a readout. Using this approach, we discovered that disruption of *KDSR*, a *de novo* sphingolipid synthesis enzyme, enhances lysosomal GCase level and activity by upregulating *GBA1* transcription, whereas loss of neuraminidase 1 increases lysosomal GCase protein levels without increasing activity, due to concurrent broad lysosomal dysfunction. These findings define divergent mechanisms regulating GCase levels and activity, offering new leads for therapeutic development.

## Introduction

Lysosomes are acidic organelles that function as the center of macromolecule catabolism and salvage within mammalian cells. Lysosomal function plays a critical role in a wide variety of human diseases, including neurodegenerative diseases such as Parkinson and Alzheimer diseases, as well as a diverse group of genetic metabolic diseases known as lysosomal storage diseases (LSDs). Gaucher disease (GD) is among the most common LSDs, resulting from biallelic pathogenic variants in *GBA1*, which encodes the lysosomal hydrolase glucosylceramidase beta 1 (GCase; EC 3.2.1.45). GD is characterized by heterogeneous clinical manifestations including hepatosplenomegaly, anemia, thrombocytopenia, bone disease and in the neuronopathic forms, central nervous system involvement. Patients with GD sharing the same *GBA1* variants can have very different disease manifestations, even affected siblings and twins (*1*). In addition, heterozygous variants in *GBA1* are the most common genetic risk factors for developing Parkinson disease (PD). Approximately 7-20% of patients with PD carry a *GBA1* variant (*2*). PD patients carrying *GBA1* variants also tend to have faster disease progression and cognitive decline (*3*). However, despite the strong genetic association between *GBA1* and PD (*4*, *5*), carriers of pathogenic *GBA1* variants have limited penetrance for PD, and the majority, even those with biallelic variants, never develop parkinsonism (*6*, *7*). Together, this indicates that additional factors exist, either environmental or genetic, that strongly modify the effect of *GBA1* variation and GCase function on disease pathogenesis. Identifying and understanding these modifiers has the potential to reveal new therapeutic approaches for treating PD and GD.

GCase is translated in the endoplasmic reticulum, where its signal peptide is cleaved. It then binds the LIMP-2 receptor, which shuttles GCase through the Golgi to lysosomes, where the enzyme reaches its mature form (*8*). Within lysosomes, the primary function of GCase is to catalyze the breakdown of glucosylceramide (GlcCer) and glucosylsphingosine (GlcSph) into their constituent parts. Loss of lysosomal GCase enzymatic activity and consequent accumulation of its substrates is known to cause GD, although whether the same mechanism underlies the association with PD risk and progression is debated (*5*, *7*, *9–12*). In addition to LIMP-2, GCase interacts with saposin C, which activates GCase by mediating its interaction with sphingolipid substrates (*13*). Additional chaperone, trafficking, and ubiquitination-related proteins are known to play a role in GCase maturation, trafficking, or activity (*14–30*). However, these proteins still fall short of explaining the full complexity of *GBA1* genotype-phenotype relationships and have yet to yield tractable therapeutic targets for modulating GCase function. The need to identify additional GCase modifiers thus remains.

The recent growth of large-scale *in vitro* genetic screening has made it possible to explore GCase modifiers in a high-throughput, comprehensive manner, helping address these gaps in understanding. Several large-scale CRISPR/Cas9-based *in vitro* genetic screens have measured GCase activity, either in arrayed format using lysate-based assays or in pooled screens leveraging fluorescent-activated cell sorting (FACS) with fluorescent GCase activity reporters (*31–33*). These screens have identified novel genes modulating GCase activity, though with limited overlap between studies and limited ability to identify therapeutically-tractable perturbations that increase GCase function. This underscores the value of screening across multiple model systems, assays, and approaches, each with its own strengths and caveats.

Here, we developed a novel image-based pooled CRISPR screening approach for identifying GCase modifiers, using GCase immunofluorescence to measure mature GCase protein levels and lysosomal localization. This microscopy-based approach leverages single-cell measurements to achieve high sensitivity for detecting both increases and decreases in mature lysosomal GCase. Overall, our approach enabled direct, specific, and high-throughput measurement of native GCase biology, allowing us to identify novel transcriptional and post-translational regulators of lysosomal GCase levels.

## Results

### Image-based pooled CRISPR knock-out screen for modifiers of lysosomal GCase levels

To identify genetic modifiers of lysosomal GCase levels, we first developed a pooled immunofluorescence screening assay in Cas9-expressing SH-SY5Y neuroblastoma cells. This assay is based on the recently developed hGCase-1/23 antibody that was raised against full length GCase and is understood to specifically recognize properly-folded, mature GCase (*34*, *35*). We modified a previously-developed optical pooled screening protocol to include saponin-based cell permeabilization and immunofluorescence with GCase and LAMP1 antibodies, followed by reverse transcription of sgRNA-containing mRNA and subsequent *in situ* amplification and sequencing (Fig. 1A, Materials and Methods) (*36*, *37*). A small library of control sgRNAs targeting *GBA1*, *SCARB2*, *LAMP1*, and *DNAJB11* (*15*) was used to optimize and validate the screening approach, with cells fixed 15 days after sgRNA lentivirus infection.

**Figure 1.**
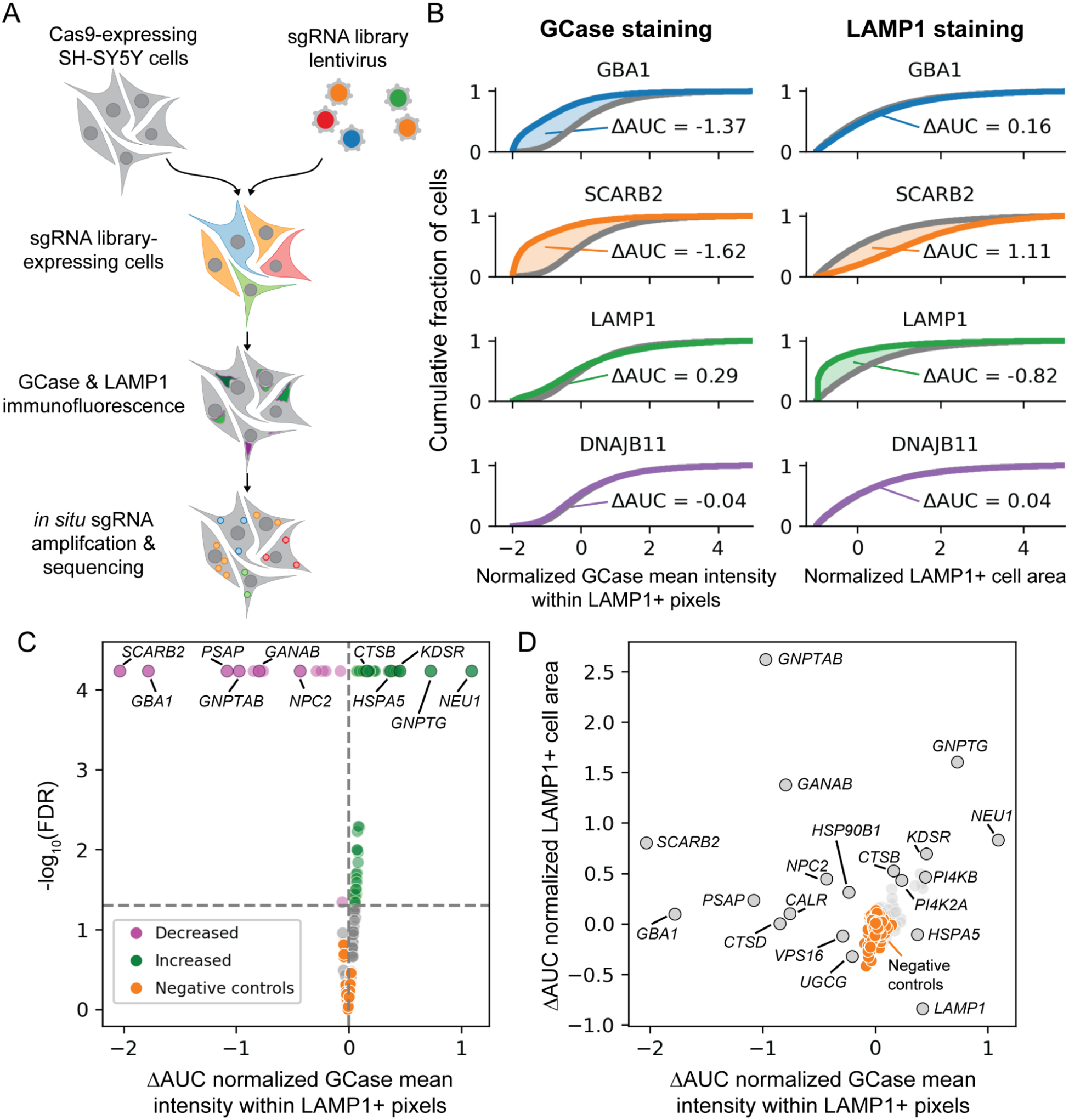
Image-based pooled screening for lysosomal GCase protein levels. (**A**) Schematic of the screening approach, which combines GCase immunofluorescence with *in situ* amplification and sequencing of sgRNA identities for each cell. (**B**) Cumulative cell distributions of normalized lysosomal GCase and LAMP1 immunofluorescence measurements for positive control sgRNA targets (blue, orange, green, or purple) compared to negative control cells with nontargeting or intergenic sgRNAs (gray) in a pooled assay optimization experiment (AUC, area under curve of the cumulative cell distribution for the indicated measurement; ΔAUC = AUC_negative control cells_ - AUC_sgRNA target cells_). (**C**) Volcano plot for mean GCase intensity within LAMP1+ pixels in the primary screen of 117 gene targets. Orange, negative control sgRNAs; green, FDR < 0.05 and ΔAUC > 0; magenta, FDR < 0.05 and ΔAUC < 0; gene ΔAUC is the median of ΔAUC values for all sgRNAs targeting the indicated gene target. (**D**) Comparison of the normalized LAMP1+ cell area and the mean GCase intensity within LAMP1+ pixels (orange, negative control sgRNAs).

To quantify changes in lysosomal GCase protein within individual cells, lysosomes were first identified as pixels that stained positive for LAMP1 (LAMP1+), a lysosomal membrane marker, within cell boundaries segmented using Cellpose (*38*). The fraction of the LAMP1+ cell area was calculated as a gross measure of lysosomal count and/or size. Mean and integrated hGCase-1/23 intensity within these LAMP1+ pixels was calculated per cell, representing per-pixel average and total amounts of GCase across all lysosomes within a cell, respectively (Methods, fig. S1A). As expected, in the *GBA1* wild-type SH-SY5Y cell line, cells with sgRNAs targeting either *GBA1* or *SCARB2*, which encodes the LIMP-2 receptor mediating GCase trafficking, demonstrated a strong cell population shift toward decreased mean lysosomal GCase staining relative to cells expressing negative control sgRNAs (Fig. 1B). In *SCARB2-*targeted cells, this decrease in GCase was accompanied with a shift toward increased LAMP1+ cell area. In contrast, *LAMP1-* and *DNAJB11-*targeted cells showed only minor changes in GCase staining, while *LAMP1* targeting produced the expected strong decrease in LAMP1 staining. This optimization with control genes confirmed our ability to detect changes in lysosomal GCase levels, either alongside or independent of broader changes to lysosomes as measured by the LAMP1+ cell area.

Following optimization of the screening protocol, we screened 117 gene targets identified from literature with evidence of involvement in GCase biology, genetic associations with PD, and/or association with an LSD. We designed five sgRNAs per gene target, along with 100 non-targeting or intergenic-targeting negative control sgRNAs, for a total library of 685 sgRNAs (Table S1). This screen revealed gene targets spanning a wide range of effects – both positive and negative – on mean lysosomal GCase staining in *GBA1* wild-type SH-SY5Y cells (Fig. 1C, Table S2). The strongest decrease in lysosomal GCase staining was seen with the control genes *SCARB2* and *GBA1*, followed by *PSAP* (encoding prosaposin, precursor of the GCase-activating protein saposin C), and several LSD-associated genes (*GNPTAB*, *GANAB*). Conversely, targeting the LSD genes *NEU1* and *GNPTG* significantly increased lysosomal GCase staining, as did *KDSR* and several genes previously associated with GCase biology (*CTSB*, *PI4KB*, *PI4K2A*, *HSPA5*) (*14*, *15*, *17*, *20*, *39–41*). For many gene targets that modified GCase protein levels, we also observed an increase in the fraction of cellular area identified as LAMP1+, potentially indicating a broader effect on lysosomal biology (Fig. 1D, Table S2).

Overall, the gene targets we identified as decreasing lysosomal GCase protein levels are largely consistent with those from recent genome-wide pooled screens for GCase activity modifiers (Fig. S1B-C) (*32*, *33*), despite differing cell models and measurement techniques. However, neither prior genome-wide screen identified any of the gene targets found to increase lysosomal GCase protein levels in our smaller screen. This discrepancy may reflect discordance between enzyme activity and protein levels, differences between cell models, or the higher sensitivity and statistical power of the single-cell immunofluorescence assay used here.

### Arrayed validation of lysosomal GCase modifiers

To validate the results of the pooled screen, eight genes of interest were selected along with positive and negative controls for follow-up evaluations of GCase and LAMP1 immunofluorescence in an arrayed format. Three individual sgRNAs for each gene target were evaluated in the arrayed experiments, including one sgRNA not used in the primary screen (Table S1). GCase staining in these arrayed experiments correlated well with pooled screen phenotypes at the same timepoint, with consistent direction of effects across all tested sgRNAs (*r* = 0.885, p = 2e-8; fig. S2A, Table S3). For most gene targets, both increases and decreases in GCase staining were amplified over time when assessed at 8 and 15 days after sgRNA infection (Fig. 2A). This is likely due to the combined effects of Cas9-mediated gene knockout, gradual protein depletion, and the accumulation of downstream effects on GCase and lysosome biology over time. This time-dependent amplification was particularly pronounced in *KDSR*-targeted cells, which showed the strongest mean GCase staining among all gene targets 15 days after sgRNA infection. The fraction of the LAMP1+ cellular area was particularly increased in *GNPTAB*-, and *GNPTG*-targeted cells (Fig. 2B), which was consistent with the results from the pooled screen.

**Figure 2.**
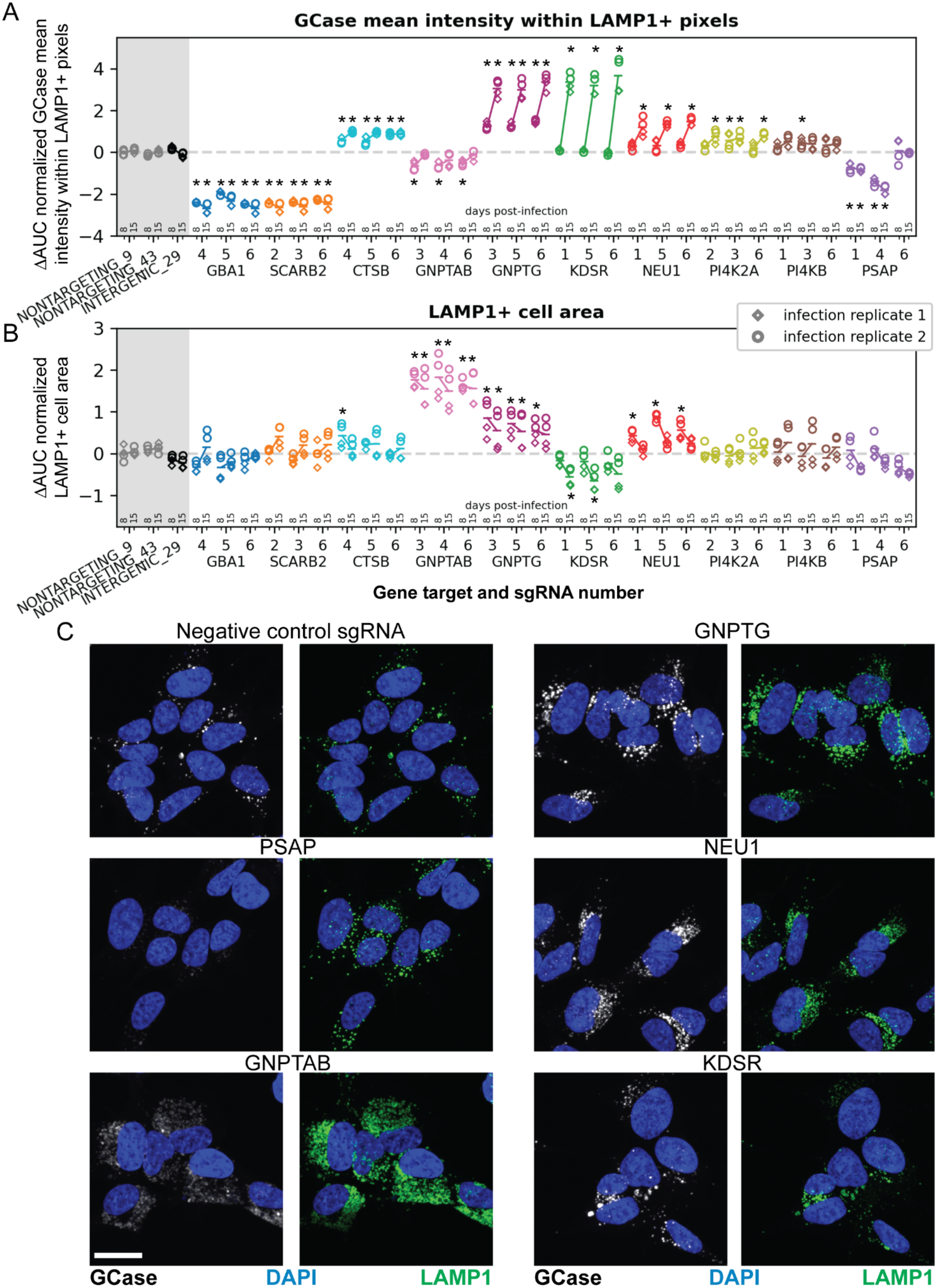
Screen hit validation with arrayed sgRNA infections. (**A**) ΔAUC of mean GCase intensity within LAMP1+ pixels and (**B**) ΔAUC of the fraction of LAMP1+ cell area for arrayed sgRNA validation experiments at 8 and 15 days post-sgRNA infection. AUC, area under curve of the cumulative cell distribution for the indicated measurement; ΔAUC = AUC_negative control cells_ - AUC_sgRNA target cells_. \**p* < 0.05 compared to negative control sgRNA samples at the matched timepoint using one-way ANOVA followed by Dunnett’s multiple comparisons test. (**C**) Example confocal immunofluorescence images of GCase (grayscale, left panels) and LAMP1 (green, right panels) for the indicated gene targets in the arrayed sgRNA validation experiments. Scale bar = 20 μm; DAPI, DNA stain (blue); intensity contrast for each channel is matched across images.

High-resolution confocal images of these polyclonal knockout cell lines confirmed these phenotypes, showing near-absent GCase staining in *PSAP*-targeted cells and strongly increased staining in *GNPTG-*, *NEU1-*, and *KDSR-*targeted cells (Fig. 2C and fig. S2B). Notably, targeting *GNPTAB* or *GNPTG*–which encode the α/β and γ subunits of GlcNAc-1-phosphotransferase, respectively–both increased LAMP1 staining, but only loss of *GNPTG* resulted in increased mean lysosomal GCase staining. This contrasts with *GNPTAB* targeting, which decreased mean GCase staining at least at the earlier day 8 timepoint. Despite this reduced mean lysosomal GCase staining, *GNPTAB*-targeted cells showed increased total per-cell integrated lysosomal GCase staining (fig. S3), owing to a large increase in lysosome number or size, as indicated by the expanded LAMP1+ cellular area (Fig. 2B).

### Lysosomal GCase levels can be modified by changes to protein production, trafficking, or intralysosomal mechanisms

We next introduced additional assays to investigate how the identified genes modulate lysosomal GCase levels: qPCR to measure *GBA1* transcript levels, ELISA to measure cellular GCase in whole-cell lysates and secreted GCase in conditioned media, and the artificial substrate 4-Methylumbelliferyl-β-D-glucopyranoside (4-MU-β-Glc) to measure cellular GCase enzymatic activity in lysates (Fig. S4, Table S3). Together, these comprehensive GCase readouts help to elucidate the underlying mechanism for each identified modifier (Fig. 3). For instance, *GBA1*-targeted cells showed decreases across all measurements of *GBA1* transcript levels, lysosomal GCase, cellular GCase protein and activity, and GCase secretion, pointing to reduced *GBA1* transcription and translation as the underlying mechanism (Fig. 3E). In contrast, *SCARB2*-targeted cells showed reduced lysosomal and cellular GCase protein, albeit with unchanged *GBA1* transcript levels and increased GCase secretion, indicating that the absence of GCase protein in these cells reflects disrupted lysosomal trafficking and consequent secretion rather than reduced protein production (Fig. 3F) (*8*, *14*). *PSAP*-targeted cells showed reduced lysosomal and cellular GCase protein despite stable levels of *GBA1* transcripts and GCase secretion. This suggests that the GCase protein reduction occurs after lysosomal trafficking (Fig. 3G), consistent with decreased GCase stability in lysosomes in the absence of the encoded saposin C protein (*42*).

**Figure 3.**
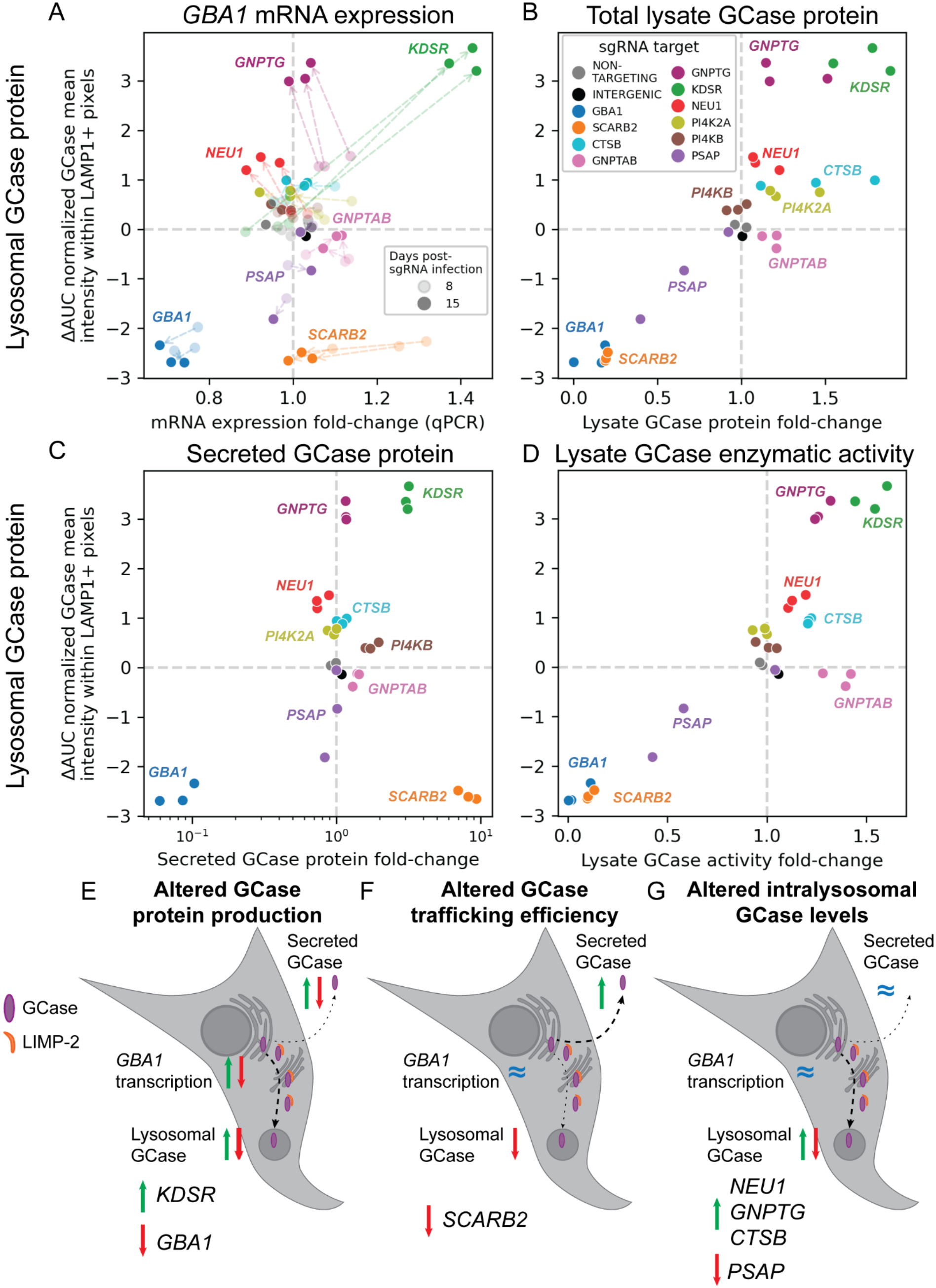
Lysosomal GCase levels can be modified during transcription, trafficking, or within lysosomes. Comparison of lysosomal GCase mean immunofluorescence to (**A**) *GBA1* mRNA expression, (**B**) total lysate GCase protein, (**C**) secreted GCase protein levels, and (**D**) 4-MU-β-Glc lysate GCase enzymatic activity, 15 days after sgRNA infection unless otherwise indicated. All fold-changes are relative to the mean of nontargeting and intergenic sgRNA samples at the matched timepoint. Datapoints represent the mean of n ≥ 2 independent infection replicates for individual sgRNAs targeting the indicated gene. See Fig. S4 for individual replicate data and statistics. AUC, area under curve of the cumulative cell distribution for the indicated measurement; ΔAUC = AUC_negative control cells_ - AUC_sgRNA target cells_. (**E-G**) Diagrams demonstrating the proposed categories of lysosomal GCase protein regulation. When GCase protein production is altered through transcriptional and/or translational changes, this is reflected in corresponding changes to lysosomal and secreted GCase protein (E). When GCase trafficking efficiency is modified, this will result in opposite changes in lysosomal and secreted GCase protein levels (F). Finally, when GCase protein levels are affected after trafficking to lysosomes, lysosomal levels increase or decrease with no changes observed in secreted GCase (G). Gene targets with evidence for each proposed mechanism are listed with their observed direction of effect on lysosomal GCase.

Among the identified modifiers, *KDSR-*targeted cells showed the strongest increase in *GBA1* transcript levels, particularly at 15 days after sgRNA delivery, which was accompanied by increases in cellular GCase protein and activity, lysosomal GCase protein, and GCase secretion (Fig. 3A-D, Fig. S4). Together, these findings implicate upregulated *GBA1* transcription as the mechanism behind how *KDSR* disruption increases GCase (Fig. 3E). *NEU1*-targeted cells showed a strong increase in lysosomal GCase protein without increases in *GBA1* transcript levels or significant changes to GCase secretion, suggesting that the protein increases were caused by processes downstream from protein production and trafficking (Fig. 3G). *GNPTAB-* and *GNPTG-*targeted cells showed increased cellular GCase protein and/or activity, consistent with the increased integrated lysosomal GCase staining for both gene targets, although the *GNPTAB-*targeted cells showed decreased *mean* lysosomal GCase staining (Fig. S3-4). This indicates that these subunits of the corresponding enzyme may affect GCase or lysosomal biology differently when disrupted. *CTSB* was previously identified as a genetic modifier of PD risk among *GBA1* variant carriers, with increased *CTSB* expression being associated with a decreased risk of developing PD (*41*). Here, we found that targeting *CTSB* increased GCase protein without changes to secretion or transcription, suggesting that modulation of GCase levels is occurring within lysosomes (Fig. 3G). We further confirmed the changes in lysosomal GCase protein by inhibiting cathepsin B activity using a selective chemical inhibitor, CA074Me (Fig. S5).

### Loss of sialidase 1 increases GCase protein within dysfunctional lysosomes

Given the increases in lysosomal GCase protein observed in *KDSR*- and *NEU1-*targeted cells, we generated single-cell clones of *KDSR* and *NEU1* knockout (KO) cells to further investigate how they modulate GCase biology (Fig. S6). *GBA1*, *SCARB2*, and *PSAP* knockout cells were also generated as controls. Western blot analysis of cell lysates confirmed elevated GCase protein levels in *KDSR* and *NEU1* knockout cells (Fig. 4A). Similarly, these two lines had increased GCase activity when measured in cell lysates using the 4-MU-β-Glc assay (Fig. 4B). To specifically measure lysosomal GCase activity, we employed LysoFQ-GBA, a recently-developed cell-permeable fluorescent probe designed to measure GCase activity within lysosomal compartments in live cells (*43*). In the LysoFQ-GBA assay, *KDSR* knockout cells exhibited increased lysosomal GCase activity (Fig. 4C), whereas no increase was observed in *NEU1* knockout cells despite their increased GCase activity measured in the 4-MU-β-Glc assay. Because this discrepancy in GCase activities measured using the two assays suggests lysosomal dysfunction, we used DQ-BSA to measure broad lysosomal protease activity and found that *GBA1* and *NEU1* knockout cells both demonstrated reduced fluorescence compared to controls, indicating compromised lysosomal proteolysis in these cells (Fig. 4D).

**Figure 4.**
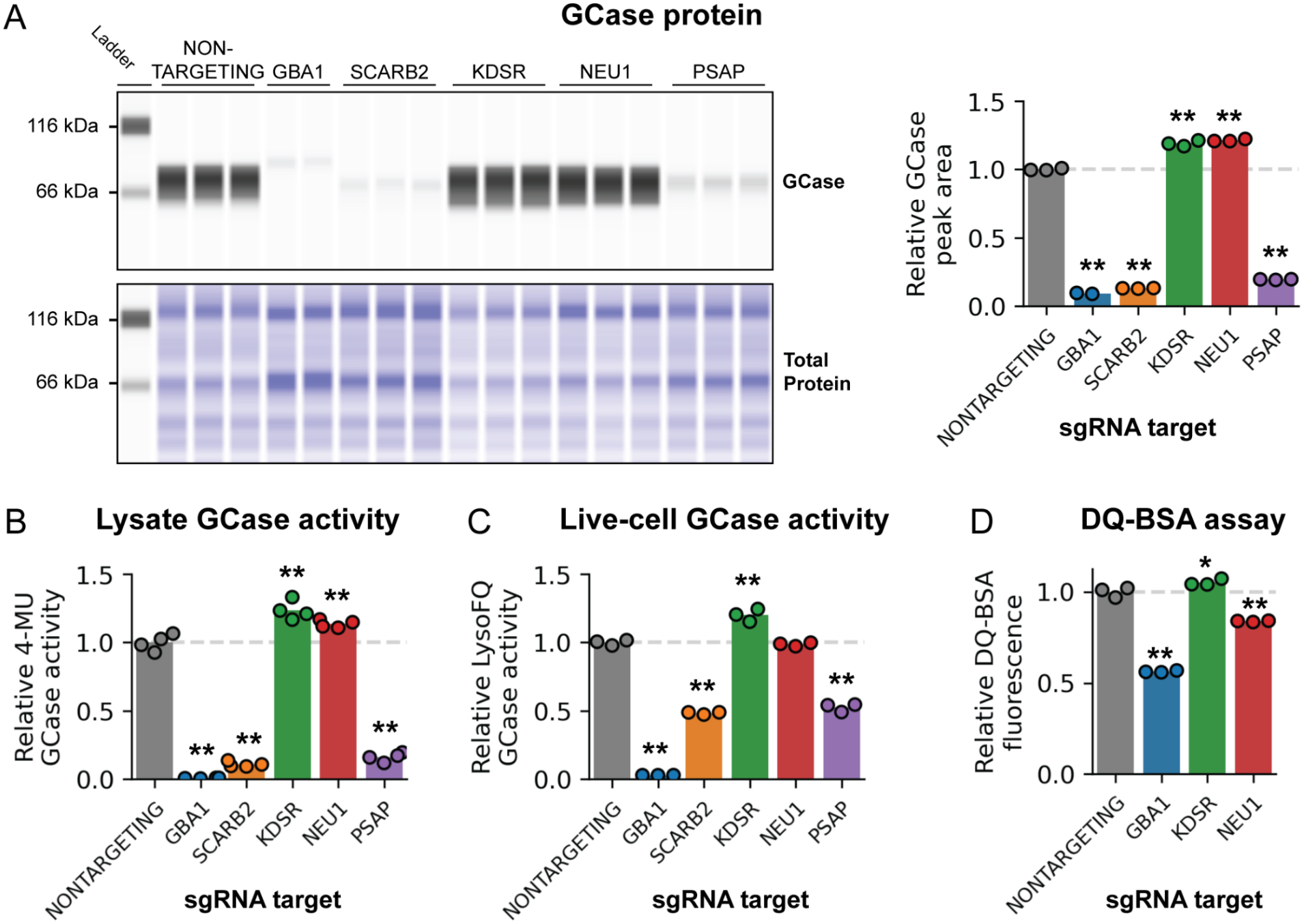
Differential modification of GCase levels and activity by *NEU1* and *KDSR*. **(A)** Cellular GCase protein levels in clonal knock-out cell lines determined by Western blot. Data represent technical replicates (*n*=2-3 blots per cell line, using the same lysates). **(B)** Cellular GCase activity levels determined by the 4-MU-β-Glc assay using cell lysates from clonal knockout cell lines. Data represent technical replicates (*n*=4 activity assays per cell line, using the same lysates). **(C)** Live-cell lysosomal GCase activity in clonal knockout cell lines determined by the LysoFQ-GBA assay. Data represent biological replicates (*n*=3 wells per cell line). **(D)** Live-cell lysosomal proteolytic activity in clonal knockout cell lines determined by the DQ-BSA assay. Data represent biological replicates (*n*=3 wells per cell line). *p < 0.05 and **p<0.01 compared to nontargeting sgRNA cell samples using one-way ANOVA followed by Dunnett’s multiple comparisons test.

To further evaluate the effects of sialidase 1, the protein encoded by *NEU1*, on GCase protein and lysosomal function, we obtained two fibroblast cell lines from patients with sialidosis, an inherited LSD that results from a deficiency of sialidase 1 (lines MNG 24-597 [*NEU1* c.649G>A/c.1230_1234delinsGCCAA] and MNG 24-598 [*NEU1* c.629C>T/c.629C>T]).

Sialidase 1 is a lysosomal enzyme that removes terminal sialic acid residues from glycoproteins and glycolipids. GCase is known to carry sialic acid modifications, which are normally removed after lysosomal trafficking (*44–47*). On Western blot, GCase protein extracted from the control line AG16104 (WT *NEU1*) migrated at ∼64 kDa, whereas GCase from the two sialidosis lines migrated at ∼77 kDa. Additionally, total GCase protein levels were elevated in MNG 24-598 (Fig. 5A). This indicates a distinct glycosylation pattern of GCase in sialidase 1 deficient cells, suggesting a failure in the removal of sialic acid residues. MNG 24-598, the patient line with the highest GCase protein levels by Western blot, also demonstrated increased cellular GCase activity when assayed with 4-MU-β-Glc (Fig. 5B). Similar to our observation in the engineered SH-SY5Y cells, this increase in cellular GCase protein and lysate activity did not translate into higher lysosomal GCase activity; the activity measured by LysoFQ-GBA was instead reduced in both sialidosis fibroblast lines (Fig. 5C). Additionally, lysosomal protease activity measured using DQ-BSA was also reduced in both patient lines (Fig. 5D). Altogether, the data from SH-SY5Y cells and sialidosis fibroblasts consistently indicate that disruption of sialidase 1 increases GCase protein levels, but fails to enhance lysosomal GCase activity due to concurrent lysosomal dysfunction.

**Figure 5.**
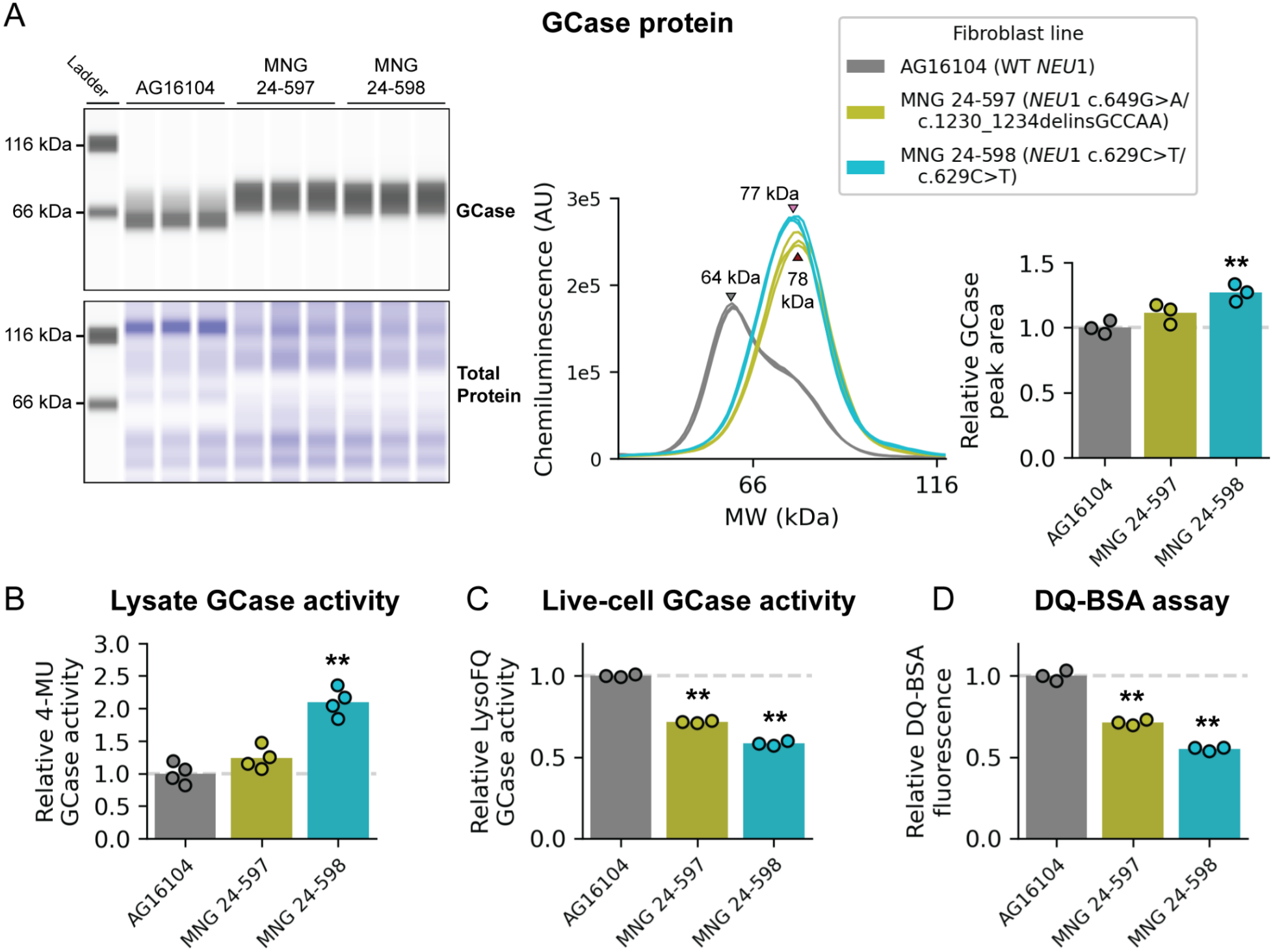
Sialidosis fibroblasts accumulate GCase of aberrant molecular weights in dysfunctional lysosomes. (**A**) GCase protein levels and molecular weights in control and sialidosis fibroblasts. Data represent technical replicates (*n*=3 blots per cell line, using the same lysates). **(B)** Cellular GCase activity levels determined by the 4-MU-β-Glc assay using fibroblast cell lysates. Data represent technical replicates (*n*=4 activity assays per cell line, using the same lysates). **(C)** Live-cell fibroblast lysosomal GCase activity determined by the LysoFQ-GBA assay. Data represent biological replicates (*n*=3 wells per cell line). **(D)** Live-cell fibroblast lysosomal proteolytic activity determined by the DQ-BSA assay. Data represent biological replicates (*n*=3 wells per cell line). \*\**p* < 0.01 compared to AG16104 control fibroblast line using one-way ANOVA followed by Dunnett’s multiple comparisons test.

### Sphingolipid homeostasis requires both KDSR-mediated *de novo* synthesis and GCase-mediated salvage pathways

*KDSR* encodes 3-ketosphinganine reductase, a key enzyme in the *de novo* sphingolipid synthesis pathway which complements the salvage pathway where GCase plays an important role (*48*). The *de novo* and the salvage pathways intersect at ceramide, which is a direct product of GlcCer breakdown by GCase, and whose levels are tightly regulated within cells. Sphingolipid *de novo* synthesis is initiated in the ER by serine palmitoyl transferase (SPT), which condenses serine with a fatty acyl-CoA, primarily palmitoyl-CoA (C16), to produce 3-ketosphinganine. This intermediate is reduced to sphinganine by KDSR, with several subsequent enzymatic steps yielding ceramide (Fig. 6A). Ceramide serves as the precursor for glycosphingolipids, such as GlcCer, which are formed by adding sugar moieties to its headgroup. Glycosphingolipids can eventually be delivered to lysosomes to enter the salvage pathway, where lysosomal hydrolases, such as GCase in the case of GlcCer, degrade them back to ceramide or further into sphingosine (Fig. 6A). To further investigate the functional interactions of KDSR, GCase, and the corresponding sphingolipid pathways, we measured gene expression and sphingolipid levels in clonal SH-SY5Y cells where either *GBA1* or *KDSR* was disrupted, and compared them with negative control cells expressing a nontargeting sgRNA (Fig. 6B-E and fig. S7-9).

**Figure 6.**
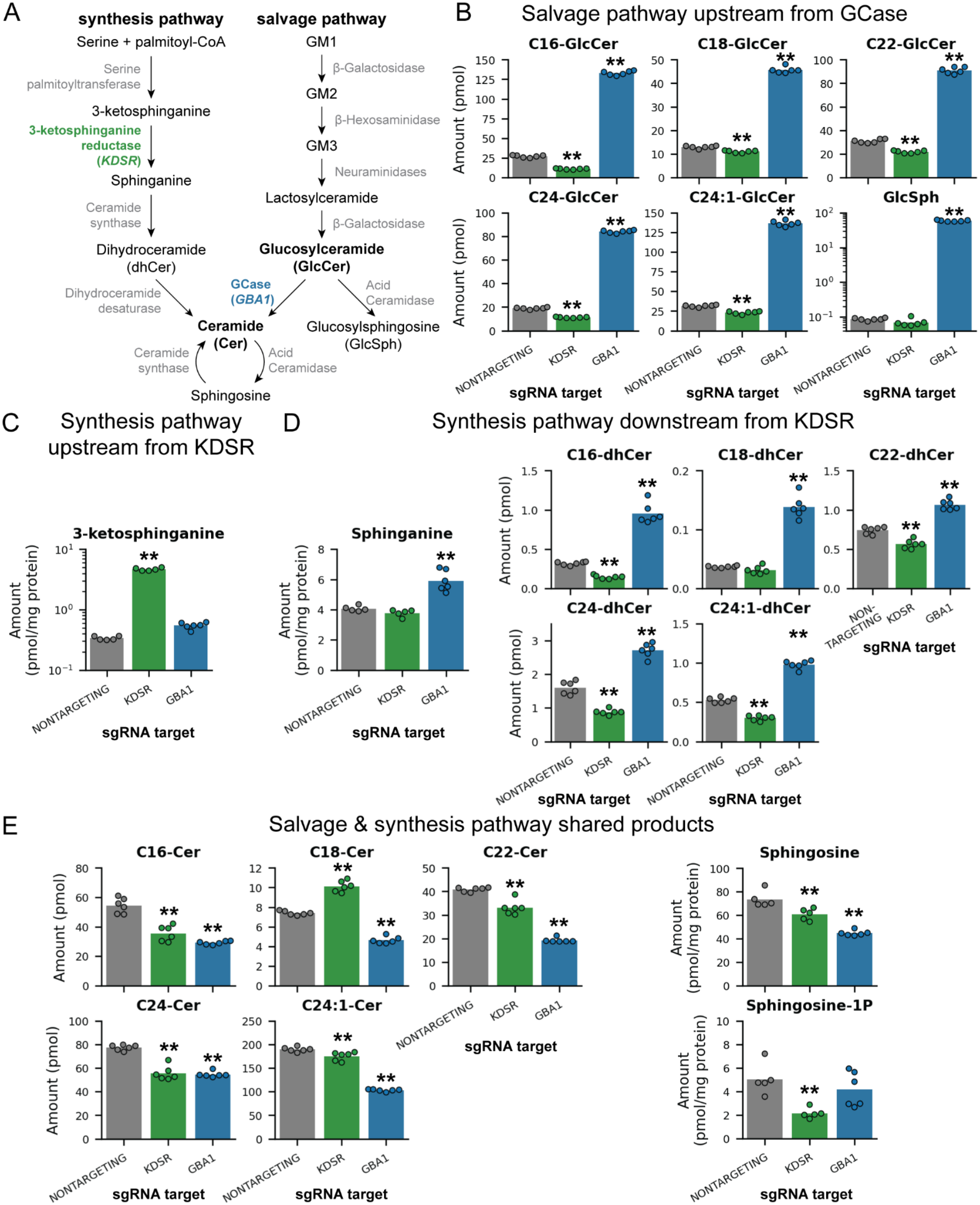
Sphingolipid homeostasis in both KDSR- and GCase-deficient cells. (**A**) Intersection of KDSR-mediated de novo synthesis and the GCase-mediated salvage pathway. (**B**) GlcCer and GlcSph levels in clonal KDSR- and GCase-deficient SH-SY5Y cells. Data represent biological replicates (*n*=6 wells per cell line). **(C)** 3-ketosphinganine levels in clonal KDSR- and GCase-deficient SH-SY5Y cells. Data represent biological replicates (*n*=5∼6 wells per cell line). **(D)** Sphinganine and dihydroceramide (dhCer) levels in clonal KDSR- and GCase-deficient SH-SY5Y cells. Data represent biological replicates (*n*=5-6 wells per cell line). **(E)** Ceramide (Cer), sphingosine, and sphingosine-1P levels in clonal KDSR- and GCase-deficient SH-SY5Y cells. Data represent biological replicates (*n*=5-6 wells per cell line). \*\**p* < 0.01 compared to nontargeting sgRNA cell samples using one-way ANOVA followed by Dunnett’s multiple comparisons test.

Genes that were transcriptionally down-regulated in *GBA1* or *KDSR* knockout cells were significantly enriched for lysosomal genes, including *LAMP1*, *LAMP2*, *PSAP*, *TFEB*, or *TFE3* (fig. S7A, F). Genes affecting sphingolipid metabolism were also enriched among genes down-regulated in *GBA1* knockout cells (Fig. S7A). Notably, *GBA1* was not differentially expressed in the clonal *KDSR* knockout cells, differing from our results in polyclonal knockout cells (Fig. S7B). However, GCase substrates GlcCer and GlcSph were uniformly decreased in *KDSR* knockout cells and strongly accumulated in *GBA1* knockout cells, potentially indicating increased and blocked salvage pathway flux, respectively (Fig. 6B and Fig. S8A). The expression of several genes involved in sphingolipid salvage upstream of GCase (*GLB1*, *HEXA*, *HEXB*, *NEU1*) was decreased in *GBA1* knockout cells, which may be a response to accumulated GlcCer, although *HEXA* and *HEXB* expression was also decreased in *KDSR* knockout cells (Fig. S7B).

In the *de novo* synthesis pathway, the KDSR substrate 3-ketosphinganine was elevated in *KDSR* knockout cells, whereas downstream ceramide precursors were consistently decreased in these cells but increased in *GBA1* knockout cells (Fig. 6C-D and Fig. S8B). This indicates that *de novo* sphingolipid synthesis is increased when GCase is disrupted, while loss of KDSR activity results in the inability to process *de novo* precursors beyond 3-ketosphinganine. Interestingly, no consistent trends in altered gene expression corresponded to the observed synthesis pathway compensation. Although the ceramide synthase gene *CERS6* is up-regulated in *GBA1* knockout cells, several other genes encoding *de novo* synthesis enzymes are down-regulated for *GBA1* or for both knockout conditions (*SPTLC1*, *SPTSSA*, *ORMDL2*, *CERS1*, *CERS2*, *CERS4*, *DEGS1*; Fig. S7C).

Downstream from both pathways, ceramide species, particularly C16, C22, and C24, along with sphingosine, were reduced in both *KDSR* and *GBA1* knockout cells (Fig. 6E and Fig. S8C). This underscores the importance of both the *de novo* synthesis and salvage pathways in maintaining sphingolipid homeostasis. At the transcriptional level, *ASAH1*, which encodes acid ceramidase, is down-regulated in both *GBA1* and *KDSR* knockout conditions, possibly as an additional mechanism of ceramide level regulation (Fig. S7E). Interestingly, most species of galactosylceramide (GalCer) were reduced with disruption of either *KDSR* or *GBA1* (Fig. S9). This potentially indicates compensatory salvage of a glycosphingolipid other than GlcCer to maintain ceramide homeostasis. Together these data support increased sphingolipid salvage, especially GlcCer degradation by GCase, as a key mechanism of cellular compensation of ceramide levels when KDSR activity is disrupted.

## Discussion

GCase is a key target for PD therapeutic development and has long been studied in the context of GD, yet many outstanding questions remain regarding PD penetrance, genotype-phenotype correlations, and genetic and environmental modifying effects. Our work leverages the hGCase-1/23 antibody, recently validated for immunofluorescence of mature lysosomal GCase, to develop an image-based pooled CRISPR screening method for GCase in individual cells. This work represents a novel high-throughput approach for identifying genetic modifiers of GCase biology and provides high sensitivity and strong statistical power compared to prior methods, through paired single-cell measurements of phenotypes and CRISPR perturbations. Simultaneous immunofluorescence of GCase and LAMP1 allowed us to distinguish genes that specifically modulate GCase from those with broader effects on lysosome biology, reflected by increased lysosome counts and/or sizes. The immunofluorescence-based pooled screening format further enables straightforward extension to larger libraries of CRISPR sgRNAs, combining with additional image-based measurements, or application across diverse cell models.

Through this pipeline, we identified several genes that modify lysosomal GCase protein levels through distinctive mechanisms. We found targeting the α/β and γ subunits of GlcNAc-1-phosphotransferase by modulating *GNPTAB* and *GNPTG* resulted in distinct effects on lysosomal GCase protein levels, while disruption of cathepsin B activity increased lysosomal GCase levels likely through a post-trafficking mechanism. *NEU1* knockout in SH-SY5Y cells, as well as *NEU1* deficiency in fibroblasts from a patient with sialidosis, increased cellular GCase levels and activity as measured by the 4-MU-β-Glc assay. GCase in these fibroblasts also showed a higher apparent molecular weight (∼77 kDa) than in control cells (∼64 kDa). Notably, this increase in enzymatic activity was not detected when lysosomal GCase activity was measured specifically within live cells using the LysoFQ-GBA assay. Previous studies have established that GCase is synthesized in the ER as a polypeptide bearing four N-linked, high-mannose-type oligosaccharides. After transport to the Golgi, rather than acquiring mannose-6-phosphate moieties like other soluble lysosomal enzymes, GCase’s oligosaccharides are instead remodeled by the addition of terminal sialic acid residues, and the enzyme is transported to lysosomes via binding to LIMP-2. Inside the lysosomes, sequential action of β-galactosidase, β-hexosaminidase, and neuraminidase progressively reduces GCase’s apparent molecular weight to its mature lysosomal form. These oligosaccharide modifications are important for GCase’s proper folding in the ER and its targeting to lysosomes, but not for its enzymatic activity (*44*, *49*). Our results align well with these prior findings: the higher apparent molecular weight of GCase in *NEU1* deficient cells reflects impaired removal of terminal sialic acids, preventing maturation into the lysosomal form. Because GCase folds into its active conformation in the ER and the N-glycan composition does not affect catalytic activity, cellular GCase activity measured by the 4-MU-β-Glc assay correlated well with the cellular GCase protein levels, both showing substantial increase in *NEU1* KO cells. Beyond GCase, loss of sialidase 1 also blocks removal of terminal sialic acids from other glycoproteins and glycolipids, causing their accumulation in lysosomes. This, in turn, seems to drive lysosomal dysfunction and enlargement, as reflected by the DQ-BSA assay and the discrepancy between lysosomal GCase activity (LysoFQ-GBA) and cellular GCase activity (4-MU-β-Glc). The increase in lysosomal GCase protein levels thus likely reflects increased protein stability in the lysosome caused by the retained sialic acids, a dysfunctional lysosomal environment, or a combination of these factors. These findings further reinforce the need to specifically evaluate lysosomal GCase using appropriate lysosomal probes.

*KDSR* encodes 3-ketosphinganine reductase, which catalyzes the reduction of 3-ketosphinganine to sphinganine and is a key member of the *de novo* sphingolipid synthesis pathway. At the level of ceramides, this pathway intersects with the salvage pathway for sphingolipid catabolism, in which GCase mediates the removal of glucose from glucosylceramides, and both pathways are required for cellular sphingolipid homeostasis. In *GBA1* KO cells, accumulation of GlcCer and GlcSph was accompanied by increased sphinganine and dihydroceramide levels, demonstrating upregulation of *de novo* synthesis to maintain sphingolipid homeostasis, as previously suggested (*50*). In *KDSR* KO cells, accumulation of its substrate, 3-ketosphinganine, was accompanied by reduced dihydroceramide and ceramide levels, underscoring the importance of *de novo* synthesis in maintaining cellular sphingolipid homeostasis. Because our mass spec-based lipidomic analysis measured only steady-state sphingolipid levels, we could not determine whether flux through the salvage pathway was increased or not in *KDSR* KO cells. However, the small but significant increase of *GBA1* mRNA levels detected following *KDSR* knockout via lentiviral transduction suggests that cells can upregulate salvage pathway genes to compensate for deficits in *de novo* synthesis, consistent with findings in zebrafish (*51*). Unlike in *NEU1* KO cells, the increase in cellular GCase protein and activity in *KDSR* KO cells was matched by increased lysosomal GCase activity in live cells, with no apparent loss of lysosomal functions. *KDSR* therefore represents an effective target for increasing lysosomal GCase activity.

Given the strong association between *GBA1* genetic variants and human pathogenic conditions including GD and PD, a better understanding of GCase regulation and its modifiers holds strong potential for identifying new therapeutic strategies to mitigate GCase-associated pathology. Current therapies in use or in trial for GD or *GBA1*-associated PD mostly target GCase itself, through infused recombinant enzyme, viral overexpression, or small molecule chaperones designed to promote GCase folding and trafficking. Here we provide evidence for a distinct mechanism by which GCase activity may be modulated: the sphingolipid salvage pathway, including GCase activity, is upregulated upon disruption of KDSR-mediated *de novo* sphingolipid synthesis, likely through transcriptional mechanisms. We also found increased GCase levels after disruption of sialidase 1, either directly through retained sialic acids, or indirectly through broad lysosomal dysfunction. Although much remains to be pursued, these mechanisms may provide opportunities to diversify GCase-focused therapeutic strategies, including through combination therapies. Additionally, the incomplete penetrance of *GBA1* variants indicates that patient selection will be key for successful clinical trials that target GCase. The GCase modifiers identified in this study, as well as those found through continued genetic screening across modalities and cell models, have the potential to provide critical information for patient stratification and understanding of clinical outcomes. Overall, the novel GCase biology identified here, as well as the immunofluorescence-based screening approach, open new possibilities for gaining a more complete understanding of GCase biology and for developing new therapies to prevent or to alleviate the associated pathologies.

## Materials and Methods

### Cell culture

SH-SY5Y cells (Millipore Sigma 94030304-1VL) were cultured in DMEM/F-12 (Thermo Fisher Scientific 11320033) supplemented with 10% fetal bovine serum (FBS, Atlas Biologicals F0500A) and 100 U/mL penicillin-streptomycin (Thermo Fisher Scientific 15140122). Lenti-X 293T cells (Takara, 632180) were cultured in high glucose DMEM with GlutaMAX (Thermo Fisher Scientific 10569010) supplemented with 10% FBS. Cell cultures were maintained in a humidified incubator (37°C, 5% CO2) and screened routinely for mycoplasma contamination.

### sgRNA design and cloning

CRISPR sgRNA sequences were selected from previously published sgRNA libraries or using the Broad Institute’s CRISPick design tool (*52–54*). For the pooled screening libraries, sgRNAs were selected by simultaneously optimizing predicted on- and off-target performance while minimizing the 5’ sequence length required to differentiate all sgRNAs during *in situ* sequencing. In total, 5 sgRNAs were selected for each of 117 target genes, along with 50 nontargeting and 50 intergenic targeting negative control sgRNAs. For arrayed validation experiments, the two best-performing sgRNAs from the initial screen were selected for each target gene, along with an additional sgRNA from the same published sources that was not included in our initial screen (Table S1).

For the pooled screen, sgRNA libraries were designed as pools of synthesized oligos (IDT oPools) and cloned as a pool into the CROPseq-puro-v2 lentiviral transfer plasmid (Addgene #127458) via Golden Gate assembly as previously described (*36*). For individual sgRNAs, forward and reverse oligos corresponding to the sgRNA sequence and overhang sequences were ordered and annealed prior to cloning into CROPseq-puro-v2, following steps 69-80 of the previously described protocol (*55*).

### Lentivirus production, transduction, and selection

CROPseq-puro-v2 sgRNA and pLentiCas9-Blast (GenScript) transfer plasmids were packaged into lentivirus using Lenti-X 293T cells. Briefly, 6 million Lenti-X 293T cells were seeded into 10-cm plates. After one day, cells were co-transfected with pMD2G (Genemedi, P-ALV-C01), pSPAX2 (Genemedi, P-ALV-C02), and transfer plasmids (1:3:4 ratio by mass, 12 μg total) using PEI (Polysciences, 24765). Cell culture media was replaced the next day. After two additional days, media containing lentiviral particles was collected, centrifuged at 1200 x g for 5 minutes, and supernatant was filtered through a 0.45 μm PES filter (CELLTREAT, 229749). Finally, the virus was concentrated using Lenti-X Concentrator (Takara Bio, 631232) and resuspended in DPBS (Thermo Fisher Scientific, 14190144) at 1/10th of the filtered supernatant volume.

SH-SY5Y cells were engineered to constitutively express Cas9 by lentiviral infection with pLentiCas9-Blast. First, 4.2e5 cells were seeded in 1 mL of media per well of a 12-well plate, with a final concentration of 8 μg/mL polybrene (Santa Cruz Biotech sc-134220). Immediately after cell plating, 100 μL of concentrated lentivirus per well was added and plates were centrifuged at 1000 x g for 2 hours at 33°C. A no virus control condition was also included to evaluate antibiotic selection. After centrifugation, plates were returned to a 37°C incubator and cell culture media was replaced approximately 3 hours later. Two days after infection, cells were split into separate wells with and without 6 μg/mL blasticidin (Thermo Fisher Scientific, A1113903). Blasticidin selection continued for 6 days, with complete selection evaluated by observing the no virus control cells that were treated with blasticidin. After a 5 day recovery period, a second round of blasticidin selection was performed with 24 μg/mL blasticidin for 6 days to enrich for the highest Cas9-expressing cells. This final polyclonal Cas9-expressing SH-SY5Y cell line was expanded and banked for use in all Cas9 experiments.

For CROPseq-puro-v2 sgRNA lentiviral infection of Cas9-expressing SH-SY5Y cells, the same protocol as pLentiCas9-Blast infection was followed, except 5.5e5 cells were infected in 1.5 mL of media per well of 12-well plates, and 0.75 μL of concentrated sgRNA lentivirus was used per well. The day after infection, cells from each infection condition were split into separate wells with and without 3 μg/mL puromycin (Thermo Fisher Scientific, A1113803). Puromycin selection continued for 2-3 days, with complete selection evaluated by observing the no virus control cells that were treated with puromycin. Lentiviral sgRNA multiplicity of infection (MOI) was estimated by comparing cell counts in the with and without puromycin conditions, aiming for an MOI of 0.1.

### Immunofluorescence

For immunofluorescence experiments, cells were plated in glass-bottom 96-well plates (Cellvis P96-1.5H-N) at 9,600 cells per well two days prior to the indicated timepoints. Cells were fixed with 4% paraformaldehyde in PBS for 30 minutes, then washed with PBS three times. Cells were permeabilized with 0.05% saponin in PBS for 1 hour at room temperature. Without washing, cells were then incubated for 1 hour at room temperature with primary antibodies targeting GCase (1:1230 hGCase-1/23) and LAMP1 (1:500 D2D11; Cell Signaling Technologies 9091) in PBS with 0.05% saponin and 3% BSA. Cells were washed with PBS three times, and then incubated for 1 hour at room temperature with goat anti-rabbit Alexa Fluor 488 (1:1000; Thermo Fisher Scientific A11008) and goat anti-mouse Alexa Fluor 568 (1:1000; Thermo Fisher Scientific A11019) secondary antibodies diluted in PBS with 0.05% saponin and 3% BSA. Cells were then washed with PBS three times, and then incubated with HCS CellMask DeepRed (1:10000; Thermo Fisher Scientific H32721) diluted in PBS for 30 minutes at room temperature. Cells were washed with PBS three times, and then changed into imaging buffer (2X SSC [Thermo Fisher Scientific AM9763] with 200 ng/mL DAPI [Sigma-Aldrich D9542]).

After imaging samples with widefield (Nikon ECLIPSE Ti2) and/or confocal microscopy (Olympus FLUOVIEW FV3000), images were analyzed using custom python functions executed in a Snakemake workflow (https://github.com/lukebfunk/GCaseOPS). First, flat-field illumination correction was applied to widefield images using a retrospective method (*56*). For images acquired with a z-stack of multiple focal planes, this dimension was reduced using either maximum intensity projection (for confocal images) or by selecting the z-slice for each channel with maximum variance after applying a Laplacian filter (for widefield images). Nuclear and cell boundaries were then segmented using CellPose (*38*) applied to DAPI and CellMask channels, respectively. Image pixels were identified as LAMP1-positive if their LAMP1 intensity was above a threshold calculated using Otsu’s method on the pixels within any cell boundary for each field-of-view. Extracted cell features were normalized to robust z-scores for each experiment by subtracting the median and dividing by the median absolute deviation of the negative control cell distribution for each feature. Summary statistics for each condition were calculated by subtracting the cumulative cell distribution area under curve (AUC) of negative control cells from that of each condition (ΔAUC = AUC_control cells_ - AUC_condition cells_; Figure S1A).

### Image-based pooled CRISPR screen

For the pooled screen, SH-SY5Y cells expressing Cas9-Blast were transduced with the lentiviral sgRNA library and selected with 2 μg/mL puromycin as described above. The cell library was propagated for a total of 15 days after lentiviral transduction before fixation, and seeded into 6-well glass-bottom plates (Cellvis P06-1.5H-N) at a density of 288,000 cells per well (30,000 cells/cm^2^) 48 hours prior to fixation. Cells were fixed with 4% paraformaldehyde in PBS for 30 minutes at room temperature, and stained for GCase and LAMP1 immunofluorescence as described above, with the exception that Ribolock RNase inhibitor (1:50 dilution; Thermo Fisher Scientific EO0384) was added to all incubation and imaging solutions, and no CellMask staining was performed. Cell phenotypes were then imaged using a widefield microscope (Nikon ECLIPSE Ti2).

Following phenotype imaging, cells were processed for *in situ* sequencing using a protocol modified from those described previously (*36*, *37*, *57*). First, cells were re-fixed with 4% paraformaldehyde (EMS 15714) and 0.03% glutaraldehyde (EMS 16019) in PBS for 30 minutes at room temperature. Cells were then washed with PBS-T wash buffer (0.05% Tween-20 in PBS) three times, then re-permeabilized with 70% ethanol for 30 minutes at room temperature. Cells were then carefully exchanged over six washes into PBS-T. Reverse transcription mix (1x RevertAid RT buffer, 250 mM dNTPs [NEB N0447L], 0.2 mg/mL recombinant albumin [NEB B9200S], 1 mM biotinylated RT primer [oRT_biotin_CROPseq-v2, /5Biosg/ACTCGGTGCCACTTTTTCAA], 0.8 U/mL Ribolock RNase inhibitor, and 4.8 U/mL RevertAid H minus reverse transcriptase [Thermo Fisher Scientific EP0452]) was added to the sample and incubated overnight at 37°C. Following reverse transcription, cells were washed 5 times with PBS-T and incubated with 0.02 mg/mL streptavidin (NEB N7021S) and 0.1 mg/mL recombinant albumin in PBS for 30 minutes at room temperature, then washed twice with PBS-T. Cells were then post-fixed with 3% paraformaldehyde and 0.1% glutaraldehyde for 30 minutes at room temperature and washed three times with PBS-T. Next, cells were incubated in a padlock probe and gap-filling reaction mix (1x Ampligase buffer [Biosearch Technologies A1905B], 0.4 U/mL RNase H [NEB M0297L], 0.2 mg/mL recombinant albumin, 100 nM padlock probe (oPD_CROPseq-v2, /5Phos/GTTTCAGAGCTATGCTCTCCTGTTCGCCAAATTCTACCCACCACCCACTCTCCAaaggacgaaaCACCg), 0.02 U/mL TaqIT polymerase [Qiagen P7620L], 0.5 U/mL Ampligase [Biosearch Technologies A3210K] and 50 nM dNTPs) for 5 minutes at 37°C and 90 minutes at 45°C, and then washed 2 times with PBS-T. Circularized padlocks were then amplified using rolling circle amplification (RCA; 1x phi29 buffer, 250 mM dNTPs, 0.2 mg/mL recombinant albumin, 5% glycerol, and 1 U/mL phi29 DNA polymerase [Thermo Fisher Scientific EP0094]) overnight at 30°C and washed 2 times with PBS-T.

For *in situ* detection of sgRNA sequences, a sequencing primer (oSBS_CROPseq-v2, GCCAAATTCTACCCACCACCCACTCTCCAaaggacgaaaCACCg) was hybridized at 1 μM in 2X SSC at 37°C for 30 minutes, and sequencing was performed using MiSeq Nano Kit v2 reagents (Illumina MS-103-1003) and a Nikon ECLIPSE Ti2 microscope as previously described (*36*). Nuclear and cell boundaries were identified by applying CellPose (*38*) to the DAPI and sequencing background signals, respectively, and *in situ* sequencing reads were identified and associated with individual cells using the previously described pipeline (*36*). Due to the tendency for elongated projections of SH-SY5Y cells to overlap, cells were included for screen analysis if they contained at least two reads matching a primary sgRNA to which the cell was assigned, and at most 1 read for any additional sgRNA. Phenotype images were pre-processed and cell features extracted and normalized within each well as described in the immunofluorescence methods section. For identifying LAMP1+ pixels in the screen, an average local Otsu threshold image was created for each well by first calculating the Otsu threshold for LAMP1 pixel intensity within each cell mask for each image, propagating these thresholds to image regions outside of cell boundaries using a watershed approach, smoothing thresholds across each image with a Gaussian filter, and then spatially averaging across all images from the same well. Gene-level ΔAUC values were calculated as the median of ΔAUC values for all 5 sgRNAs targeting a given gene. Nontargeting and intergenic-targeting sgRNAs were randomly grouped into artificial negative control genes of 5 sgRNAs each for p-value calculation. Raw p-values for the gene-level ΔAUC of a given phenotype measurement were computed by comparing gene scores to null distributions of corresponding bootstrapped gene-level ΔAUC from cells expressing negative control sgRNAs as described previously (*58*). Separate null distributions were computed for each gene target by first performing 1,000 cell samplings of matched cell sample sizes for each sgRNA, then 100,000 samplings of 5 corresponding null sgRNA distributions for each gene. The Benjamini-Hochberg procedure was applied to the raw p-values to obtain the false-discovery rate (FDR) q-values.

### *GBA1* RT-qPCR

*GBA1* expression in polyclonal SH-SY5Y CRISPR knockout cell lines was measured using the Cells-to-CT 1-Step TaqMan Kit (Thermo Fisher Scientific A25602) following the manufacturer’s protocol. Two days prior to the indicated timepoints, cells were plated in 96-well plates at 20,000 cells/well. On the indicated day, cell lysates were collected in 50 uL of lysate buffer per well. RT-qPCR was performed with 1 uL of lysate in the provided master mix, with *GBA1* (Thermo Fisher Scientific Hs00164683_m1) FAM TaqMan assay, and *HPRT1* (Thermo Fisher Scientific Hs02800695_m1) VIC TaqMan assay as a control housekeeping gene. Fold change compared to negative control cell conditions from the same infection replicate and timepoint was calculated as 2^-ddCq, where ddCq for each biological replicate is dCq - mean(dCq_Negative controls_) averaged across two technical replicates, and dCq for each replicate is Cq_GBA_ - Cq_HPRT1_.

### Lysate 4-MU-β-Glc GCase activity assay

GCase enzymatic activity was determined based on cleavage of the fluorogenic substrate 4-methylumbelliferyl-β-D-glucopyranoside (4-MU-β-Glc). Briefly, freshly-prepared GCase buffer [McIlvaine buffer (0.2 M Na2HPO4 and 0.1 M citric acid titrated to pH 5.4); cOmplete™, Mini, EDTA-free Protease Inhibitor Cocktail (Roche, 11836170001); 0.25% (v/v) Triton X-100 (Sigma-Aldrich, T9284)] was activated with 0.2% (w/v) sodium taurocholate (Sigma-Aldrich, 86339). Protein was extracted from cells in GCase buffer through pipetting, at least two 10-sec pulsed bath sonication steps (S-4000, Misonix), and three freeze-thaw cycles. The lysates were then centrifuged for 15 min (21,000 x g; 4°C), and the supernatant containing extracted protein was collected. Protein concentration was measured with the BCA Protein Assay Kit (Thermo Fisher Scientific, 23225), and samples were diluted to 1 µg/µL, unless specified otherwise. Final protein concentration was verified by a second BCA assay and used for data normalization.

The 4-MU-β-Glc GCase activity assay was conducted in a Greiner black 384-well plate (Greiner, 781209). Protein samples were added (10 µL/well) and further diluted with GCase buffer (5 µL/well). The plate was sealed, centrifuged, and incubated (37°C) in a shaking plate incubator at 600 rpm for 15 min. After brief centrifugation, 15 µL of assay buffer (2.5 mM 4-MU-β-Glc; 0.25% v/v DMF in GCase buffer) was added to each assay well. The plate was sealed, centrifuged, and incubated (37°C) for 60 min, shaking at 450 rpm. After incubation, the plate was centrifuged, and 30 µL of 1 M glycine stop solution (pH 10.5) was added to each well. Fluorescence was top read on a FlexStation 3 Multi-Mode Microplate Reader (Molecular Devices; 365 nm excitation wavelength; 449 nm emission wavelength; 435 nm cutoff; 6 reads/well).

### GCase ELISA assay

GCase protein concentration in SH-SY5Y cell lysates and conditioned media was measured using a Human GBA ELISA Kit (Abcam ab315298) following the manufacturer’s protocol. Two days prior to the indicated timepoints, cells were plated in 6-well plates at 600,000 cells per well and no media changes were performed during the last two days. Conditioned media was collected by carefully pipetting the media off of the cell cultures prior to harvesting lysates, centrifuging the media for 10 minutes at 500 x g, and saving the supernatant. Cell lysates were prepared using the same protocol as for the 4-MU-β-Glc GCase activity assay. Lysate protein concentration was measured using BCA, normalized to 3.33 µg/mL in the provided cell extraction buffer PTR, and then 50 uL diluted volume was loaded as input to the ELISA assay. Conditioned media was diluted in cell extraction buffer PTR such that the media volume represented in a 50 uL ELISA input was an equivalent fraction of total media in the original cell culture well as 100 ng of lysate protein was of the total cell lysate protein from the same well. Final protein concentration of diluted lysate and conditioned media was verified by a second BCA assay and used for data normalization. TMB substrate development of the ELISA assay was measured kinetically by absorbance at 600 nm on a SpectraMax iD3 Multi-Mode Microplate Reader (Molecular Devices) until OD600 reached approximately 1 for the highest concentration standard wells (roughly 10 minutes). The reaction was then stopped with the provided stop solution, and a final endpoint absorbance measurement at 450 nm was recorded as the final value. After normalization to input protein concentration, fold change of GCase protein was calculated relative to the mean value of negative control cells from the same infection replicate and timepoint.

### Clonal knockout cell line generation and validation

SH-SY5Y cells stably expressing Cas9-Blast were transduced with lentivirus containing selected individual sgRNAs in CROPSeq-puro-v2 as described previously (SCARB2 sgRNA #2: AATCCAGAGGAGATCCTCAG; NONTARGETING sgRNA #9: AAGCCATTGTATAACTCCAG; KDSR sgRNA #6: ACTGTGATGTAGACATTATA; GBA1 sgRNA #6: AATCGGATATAACATCATCC; NEU1 sgRNA #6: ACGGGGCCTTAGTGTATCAC; PSAP sgRNA #4: GTGACTCAGCCAAAGGACGG) and selected with 2 mg/mL puromycin. Single-cell clones were derived after selection and target gene knockout was confirmed by genomic DNA sequencing and Western blotting. For genomic DNA sequencing, a *KDSR* amplicon of 650-bp was amplified using primers 5’-ctcagggacagttctggactg-3’ and 5’-gacatgtaggatactgacctttgttctg-3’; a *NEU1* amplicon of 643-bp was amplified using primers 5’-gtctcctcagcgatgatcatgg-3’ and 5’-gtaccattgctgaagctccatcg-3’; a *GBA1* amplicon of 877-bp was amplified using primers 5’-gacctcaaatgatatacctg-3’ and 5’-agcagacctaccctacagttt-3’. PCR-purified amplicons were sequenced at Plasmidsaurus using their Premium PCR service, and sequence reads were aligned with the target site using CRISPResso (https://crispresso2.pinellolab.org/).

### Simple Western Automated Western Blot JESS System

SH-SY5Y cells were resuspended in RIPA buffer supplemented with EDTA-free protease inhibitor tablet per 10 mL of buffer (Pierce A32965), lysed through sonication and 3 cycles of freeze-thaw. After incubation on ice for 30 min, lysates were centrifuged at 21,000 × g for 15 minutes at 4°C, and the supernatant was collected for western blot analysis. Protein concentration was determined by BCA (Thermo Fisher Scientific, 23225) according to manufacturer’s instructions and absorbance values were detected on FlexStation 3 Multi-Mode Microplate Reader (Molecular Devices). Comprehensive instructions for Jess (Bio-Techne, 004-650) are provided by the manufacturer. Runs were set up according to instructions in the EZ Standard Pack 1 (Bio-Techne, PS-ST01EZ-8). In brief, the DTT was prepared with 40 μL of deionized water and the biotinylated ladder with 20 μL of deionized water respectively. Fluorescent 5X Master Mix was prepared with 20 μl of Sample Buffer and 20 μl of the DTT solution. Samples were prepared by combining one-part fluorescent master mix with four parts sample to a final concentration of 1 μg/μl. Samples and a biotinylated ladder were incubated for 5 min at 95 C. Fluorescence Separation Capillary Cartridges (Bio-Techne, SM-FL001) were loaded according to instructions in the RePlex pack (Bio-Techne, RP-001) with 4 μL sample per well. Primary antibodies (GBA/GCase [Abnova, H00002629-M01], KDSR [ProteinTech, 16228-1-AP], LIMP2 [Abcam, ab314217], PSAP/saposin C [Proteintech, 18398-1-AP]) were diluted in antibody diluent 2 and normalization was based on total protein or reference gene. Plates were centrifuged for 5 min at 1000 × g before addition of wash buffer, luminol-peroxide mix and RePlex reagent. Visualization was performed with SW Compass (Simple Western).

### Live-cell LysoFQ GCase activity assay

To measure lysosomal GCase Activity, cells were treated at 75% confluency with 5 μM of LysoFQ-GBA (BioLegend #421948) in the cell growth media and incubated at 37°C for 1 hour. At the end of the treatment, cells were washed with PBS containing 10µM Conduritol-B-epoxide, CBE (Sigma-Aldrich #C5424). Cells were collected and resuspended in cell growth media containing 10 µM CBE and geometric mean fluorescence intensities were determined using a CytoFLEX S Flow cytometer. Visualization was performed via FlowJo v10.

### DQ-BSA assay

To evaluate lysosomal protease activity, cells were treated with media containing 10 μg/mL DQ Red BSA (Thermo Fisher Scientific D12051) at 37°C for four hours. At the end of the incubation, cells were washed with PBS, collected and resuspended in cell growth media. DQ-BSA geomean fluorescence intensities were determined using a CytoFLEX S flow cytometer. Visualization was performed via FlowJo v10.

### Sialidosis fibroblast cell culture

NEU1 variant fibroblasts were provided by CJ Tifft under NIH protocol 01-HG-0107 as gratefully acknowledged. Fibroblasts were cultured in Dulbecco’s Modified Eagle’s Medium (DMEM) supplemented with 15% fetal bovine serum (FBS; R&D systems, G22133) and with 1X penicillin-streptomycin (Thermo Fisher Scientific, 15140-122) at 37°C.

### RNA-sequencing

SH-SY5Y cells were lysed in Zymo DNA/RNA Shield and sent to Plasmidsaurus for RNA-seq analysis, which provides 3’ end counting for transcriptome-wide differential gene expression data. Unique molecular identifiers were added during cDNA creation, and ∼10M deduplicated 3’ end counting reads (20M raw reads) were obtained from each sample. After sequencing, raw files were checked for quality using FastQC v0.12.1 with aggregation using MultiQC v1.28. Quality control was performed using FastP v0.24.0 to remove adapter sequences and low-quality bases. Genome alignment of trimmed reads was performed using STAR v2.7.11b. We aligned reads to the GRCh38 reference genome with GENCODE release 33. To quantify transcripts, RSEM v1.3.3 was used. Genes were filtered for analysis to only include those having at least 10 expected read counts for at least 3 samples. Expected counts for the remaining genes were used as input to DESeq2 for differential expression analysis, including application of log fold-change shrinkage. Pathway over-representation analysis was performed using WebGestalt 2024 and KEGG, with down-regulated genes defined as those with FDR<0.05 and log2(fold change)<0 in the differential expression analysis, and the reference gene set including all genes passing the minimum expression threshold. All analyses were performed using R version 4.5.2 and utilized the resources of the National Institute of Health Biowulf computing cluster.

### Lipidomics

SH-SY5Y cells were pelleted in ice-cold DPBS and stored at -80°C prior to analysis. Lipid extraction and analysis were performed for ceramide, dihydroceramide, glucosylceramide, glucosylsphingosine, galactosylceramide, and galactosylsphingosine species by the Analytical Unit of the Lipidomics Shared Resource at the Medical University of South Carolina (MUSC) Hollings Cancer Center using supercritical fluid chromatography (SFC) separation coupled with tandem mass spectrometry (MS/MS) detection. Extracted lipid samples and synthetic standards were processed on a setup comprising a Waters Acquity SFC/UPC2 Chromatography System and TSQ Quantum Access Max Triple Quadrupole Mass Spectrometers (Thermo Fisher Scientific) operating in positive MRM mode and employing a gradient elution. Quantitation required the generation of analyte-specific eight-point calibration curves (analyte/internal standard peak area ratio versus analyte concentration), as described previously. Lipid measurements (pmol/total sample) were normalized to cell counts of each sample.

Lipid extraction and Sphingoid Bases Panel analysis was performed by the Lipidomics Core at the University of California San Diego to measure sphingosine, sphinganine, sphingosine-1-phosphate, and 3-ketosphinganine fully quantitatively and normalized by protein content of each sample.

## Supplemental information

**Table S1.** CRISPR sgRNAs used in this study.

**Table S2.** Pooled screen results.

**Table S3.** Arrayed validation results.

## Resource availability

Screening and RNA sequencing data generated in this study will be deposited in publicly accessible repositories, and are available upon request in the interim. All original code has been deposited at GitHub and is publicly available at https://github.com/lukebfunk/GCaseOPS.

## Acknowledgements

The contributions of H.E., N.F., E.S., and Y.C. was supported by the Intramural Research Programs of the National Human Genome Research Institute (ZIA HG200336-19), National Institutes of Health, Department of Health and Human Services. The contributions of the NIH author(s) are considered Works of the United States Government. The findings and conclusions presented in this paper are those of the authors and do not necessarily reflect the views of the NIH or the U.S. Department of Health and Human Services.

The NEU1 variant fibroblasts, provided by Dr. C.J. Tifft under NIH protocol 01-HG-0107, are greatly acknowledged. GCase antibody hGCase-1/23 was a gift from Ravi Jagisia (Roche Pharma Research and Early Development, Roche Innovation Center, Basel, Switzerland).

## Supplementary Figures

**Figure S1.**
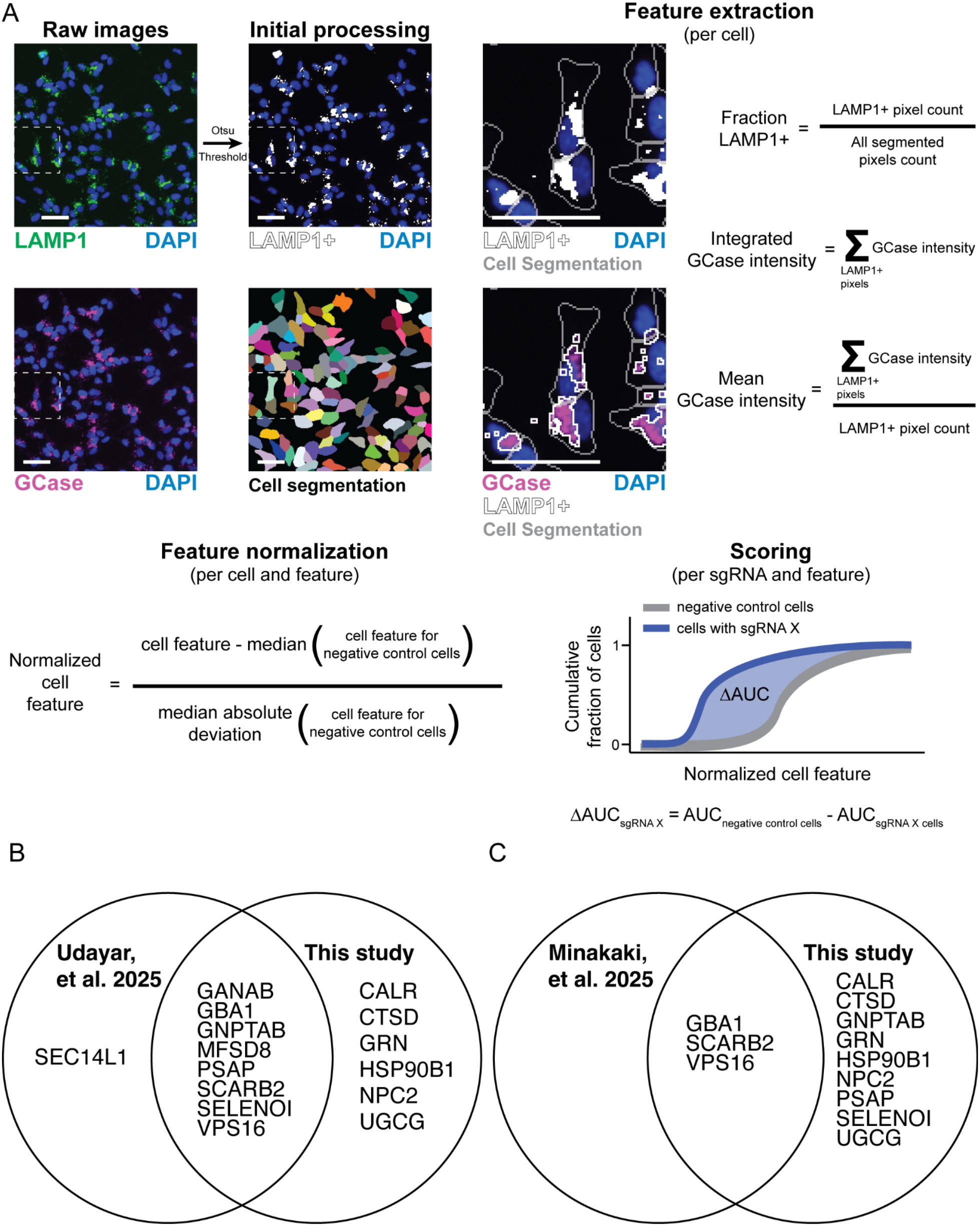
Image processing overview and comparison to prior screens for decreased GCase activity. **(A)** Overview of image processing and phenotype scoring approach for pooled screens. Scale bar = 50 μm. AUC, area under curve of the cumulative cell distribution for a given feature measurement. **(B-C)** Venn diagrams comparing genes identified in the primary screen of this study to decrease lysosomal GCase levels, with genes found in FACS-based genome-wide CRISPR knock-out or knock-down screens to decrease GCase activity in H4 cells (*32*) (B; N=117 total genes screened in both studies; p = 3.77e-8, Fisher’s exact test) or HEK-293 cells (*33*) (C; N=94 total genes screened in both studies; p = 1.6e-3, Fisher’s exact test). Genes found in either the focused or genome-wide screen in Udayar, et al. are included as hits; genes screened in only one of the studies for each corresponding comparison are not listed in the Venn diagram nor included in the background gene set for the statistical test.

**Figure S2.**
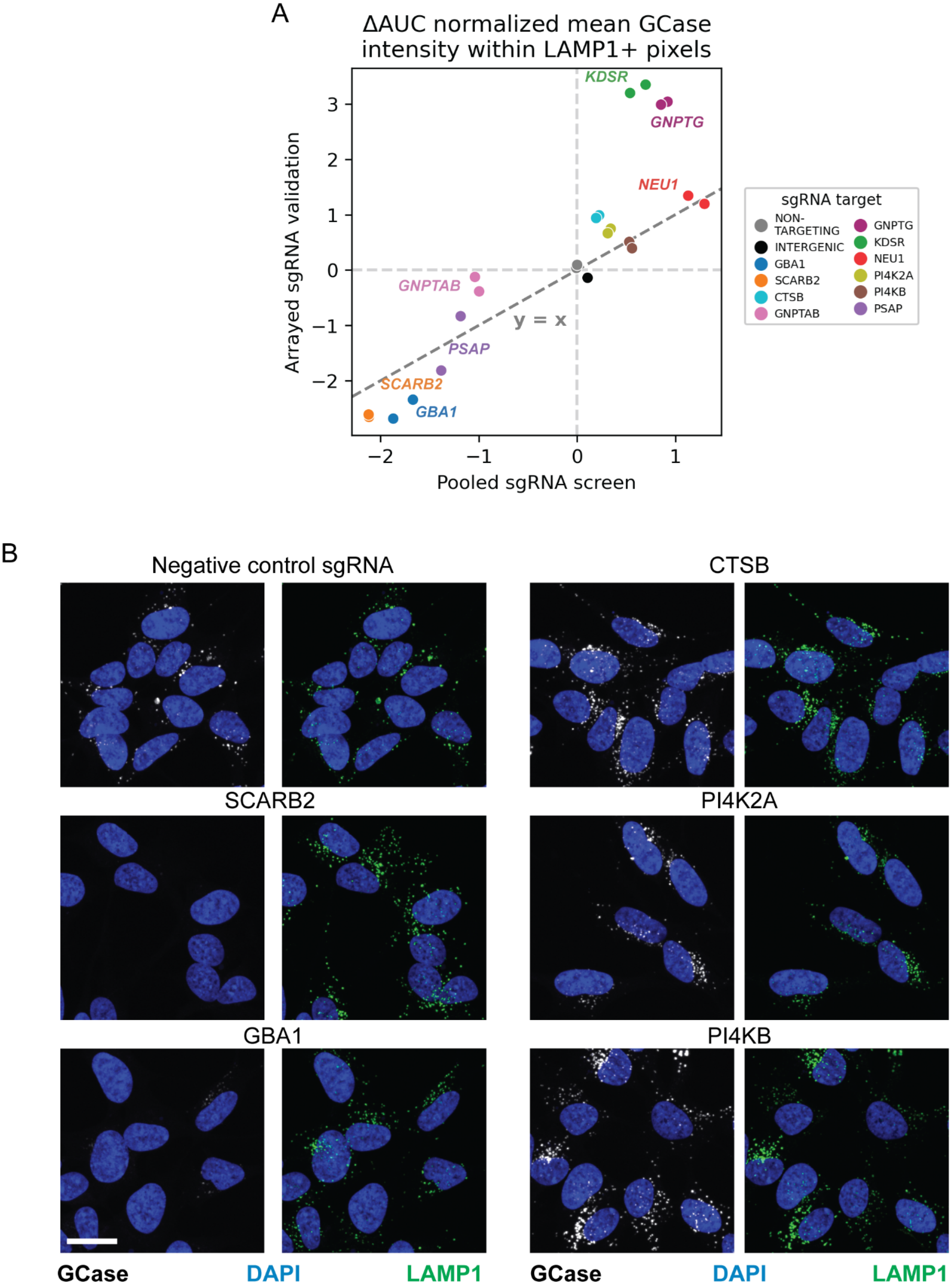
Arrayed validation of pooled screen hits. (**A**) Comparison of ΔAUC normalized mean GCase intensity within LAMP1+ pixels for the primary pooled screen (x-axis) and the arrayed sgRNA validation, averaged across infection replicates at day 15 (y-axis). AUC, area under curve of the cumulative cell distribution for the indicated measurement; ΔAUC = AUC_negative control cells_ - AUC_sgRNA target cells_. (**B**) Additional example confocal immunofluorescence images of GCase (grayscale, left panels) and LAMP1 (green, right panels) for the indicated gene targets in the arrayed sgRNA validation experiments; see also Fig. 2B. Negative control sgRNA cell images are reproduced from Fig. 2B for comparison. Scale bar = 20 μm; DAPI, DNA stain (blue); intensity contrast for each channel is matched across images.

**Figure S3.**
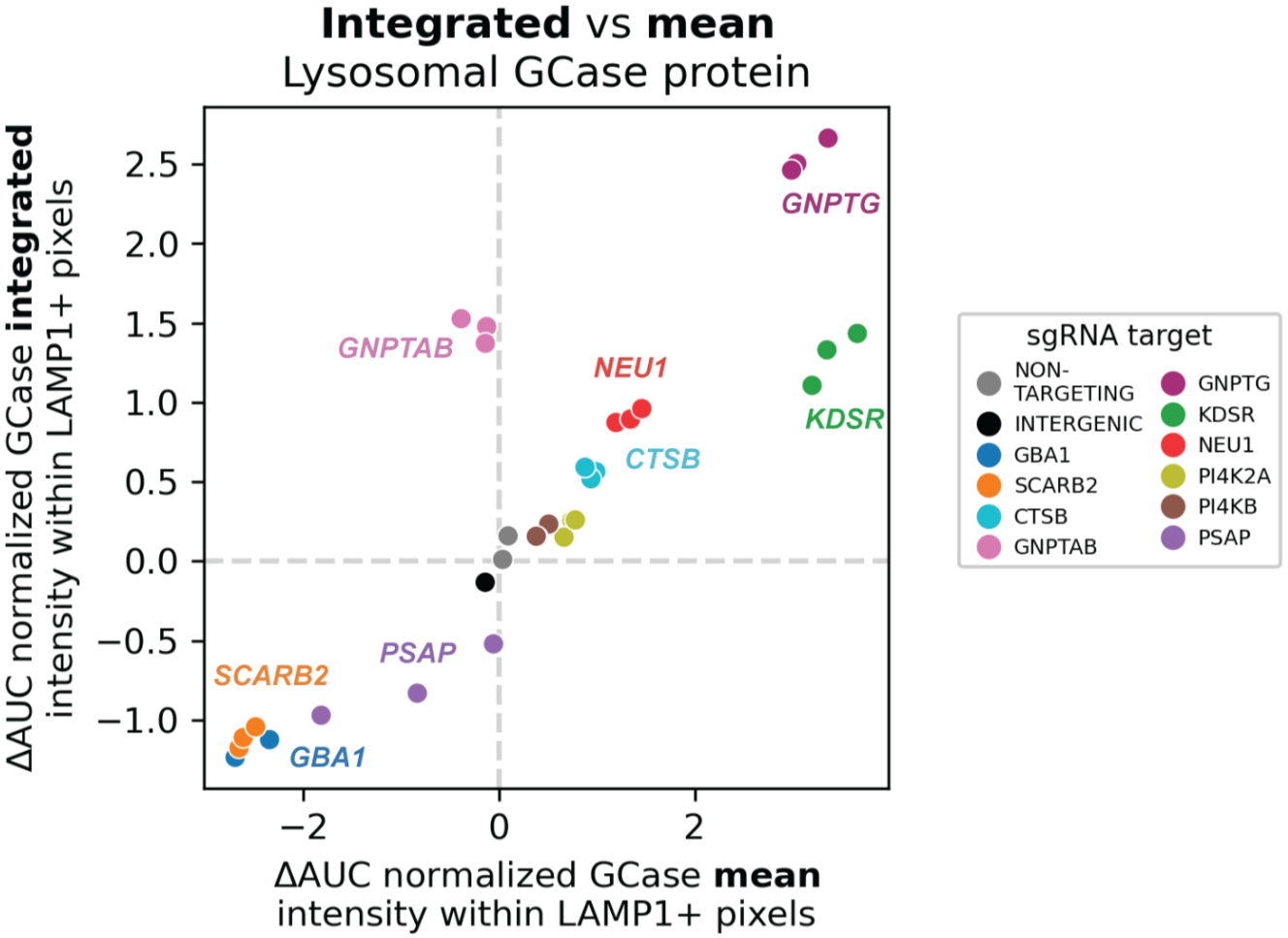
*GNPTAB*-targeted cells show strong increases in *integrated* lysosomal GCase staining, despite a slight decrease in *mean* intensity. Comparison of ΔAUC normalized scores for *integrated* (y-axis) and *mean* (x-axis) GCase intensity within LAMP1-positive pixels for each sgRNA at day 15, averaged across infection replicates. AUC, area under curve of the cumulative cell distribution for the indicated measurement; ΔAUC = AUC_negative control cells_ - AUC_sgRNA target cells._

**Figure S4.**
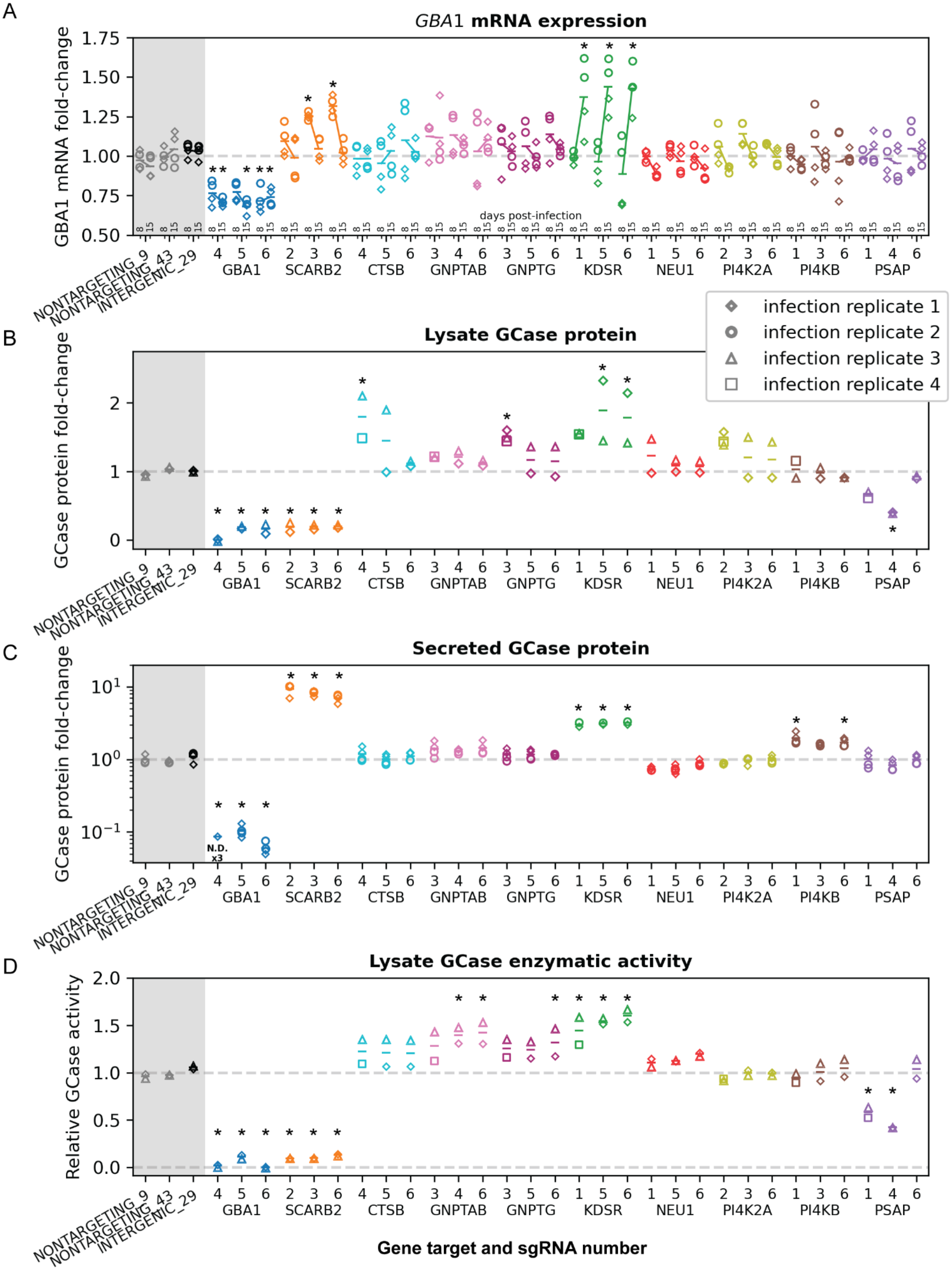
*GBA1* mRNA and GCase protein and activity measurements for arrayed validation sgRNAs. (**A**) *GBA1* mRNA expression, (**B**) total lysate GCase protein, (**C**) secreted GCase protein levels, and (**D**) 4-MU-β-Glc lysate GCase enzymatic activity for each sgRNA at 15 days post-sgRNA infection unless otherwise noted. All measurements are relative to the mean of nontargeting and intergenic sgRNA samples at the matching timepoint. N ≥ 2 independent infection replicates for each sgRNA and measurement technique. Infection replicate numbers indicate samples that were infected, collected, and processed in parallel. \**p* < 0.05 compared to nontargeting and intergenic sgRNA samples at the matched timepoint using one-way ANOVA followed by Dunnett’s multiple comparisons test; N.D., none detected.

**Figure S5.**
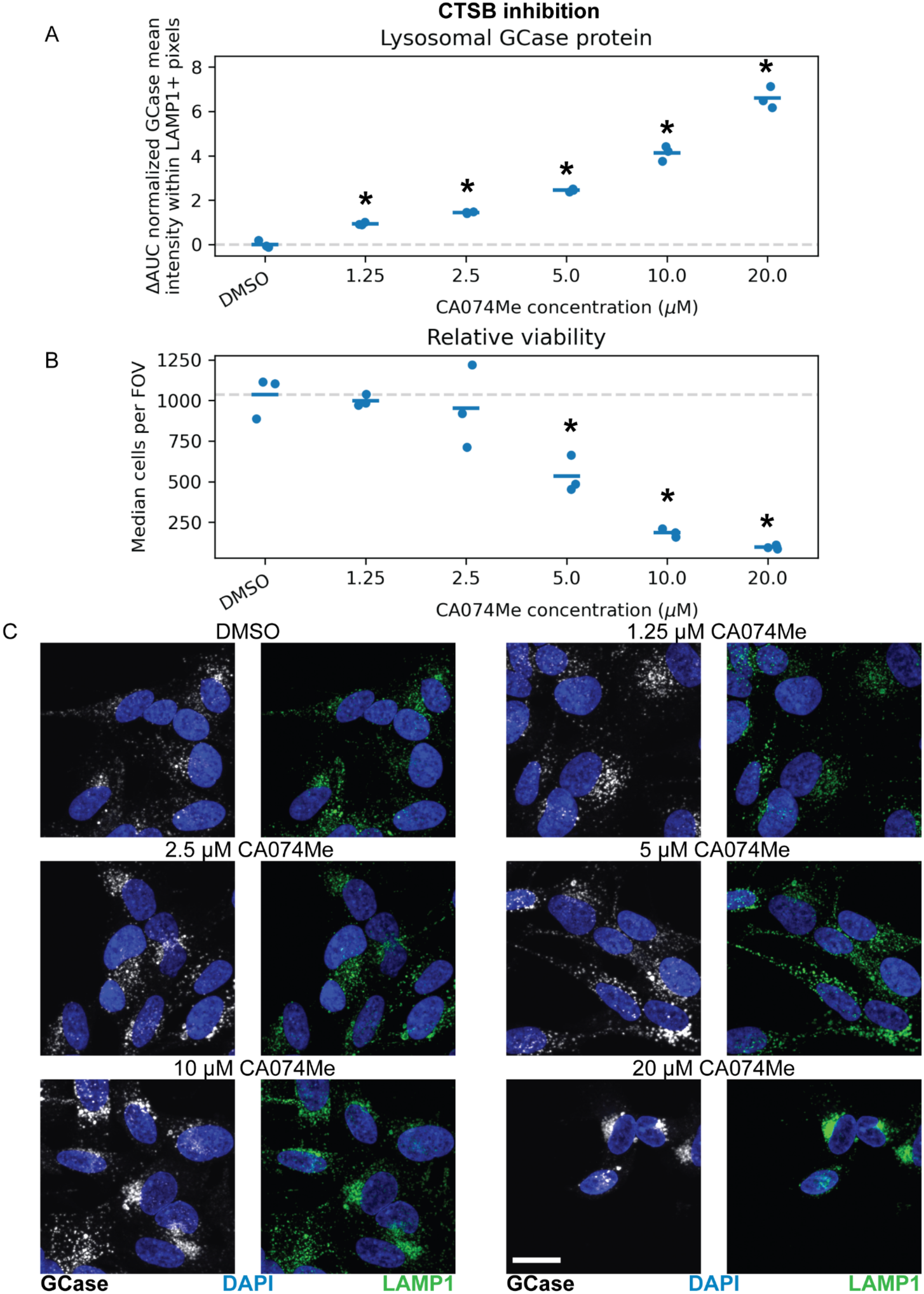
CTSB inhibition increases lysosomal GCase levels. (**A**) ΔAUC of mean GCase intensity within LAMP1+ pixels and (**B**) median cells per immunofluorescence FOV (metric of relative cell viability) for WT SH-SY5Y cells treated for 48 hours with DMSO or the indicated concentration of CTSB inhibitor CA074Me (n=3 replicate wells per condition). FOV, field-of-view; AUC, area under curve of the cumulative cell distribution for the indicated measurement; ΔAUC = AUC_negative control cells_ - AUC_sgRNA target cells_. *p < 0.05 compared to DMSO-treated samples using one-way ANOVA followed by Dunnett’s multiple comparisons test. (**C**) Example confocal immunofluorescence images of GCase (grayscale, left panels) and LAMP1 (green, right panels) for SH-SY5Y cells treated with DMSO (control), or the indicated concentration of CA074Me. Scale bar = 20 μm; intensity contrast for each channel is matched across images.

**Figure S6.**
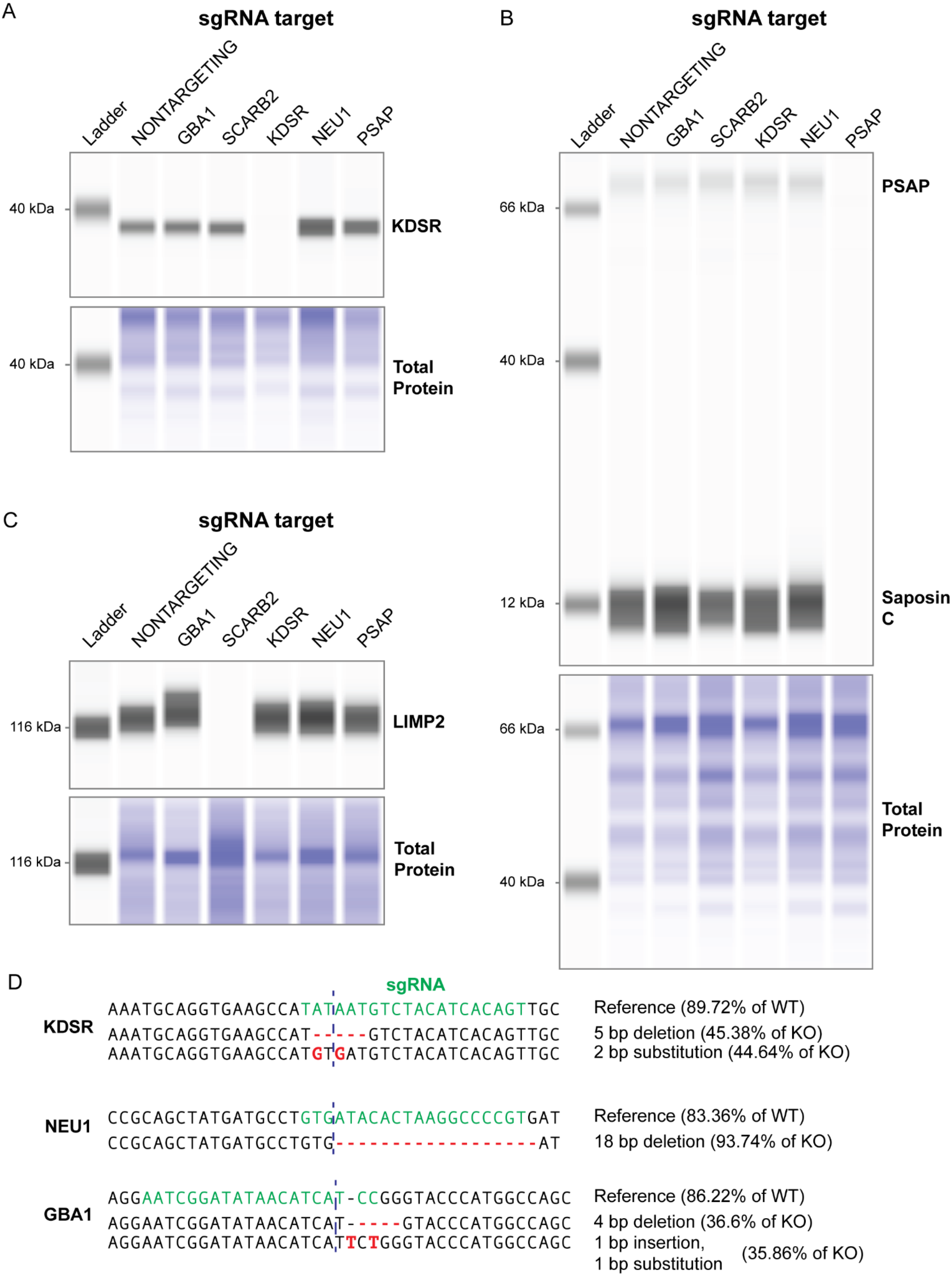
Validation of SH-SY5Y clonal knockout cell lines. Western blots showing protein depletion of KDSR (**A**), PSAP (**B**), and LIMP2 (**C**) for the corresponding knockout cell lines. (**D**) Amplicon sequencing of CRISPR sgRNA target sequences for *KDSR*, *NEU1*, and *GBA1* clonal knockout cell lines.

**Figure S7.**
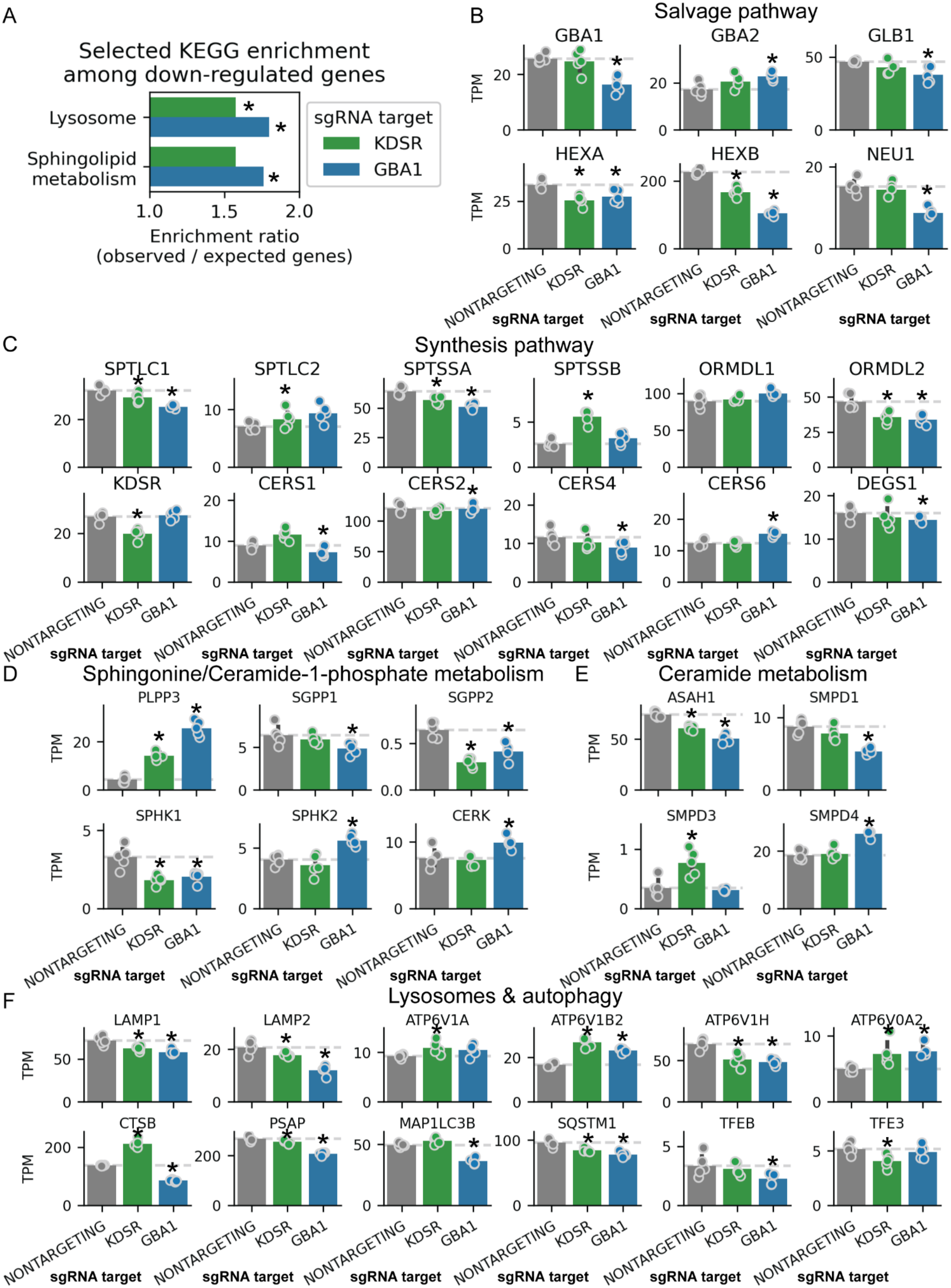
Transcriptional response to sphingolipid pathway disruption in clonal SH-SY5Y knockout cell lines. (**A**) Over-representation of relevant KEGG pathways among genes down-regulated in *GBA1* or *KDSR* knockout cell lines compared to negative control cells expressing a nontargeting sgRNA. *FDR < 0.05, Fisher’s exact test corrected by Benjamini-Hochberg, with down-regulated genes defined as FDR < 0.05 and log_2_(fold change) < 0 from DESeq2 differential expression analysis and all expressed genes included in the reference set. (**B-F**). Expression levels of selected sphingolipid, lysosome, and autophagy pathway genes for *KDSR* and *GBA1* knockout cell lines, compared to negative control cells expressing a nontargeting sgRNA. TPM, transcripts per million. *FDR < 0.05 from DESeq2 differential expression analysis.

**Figure S8.**
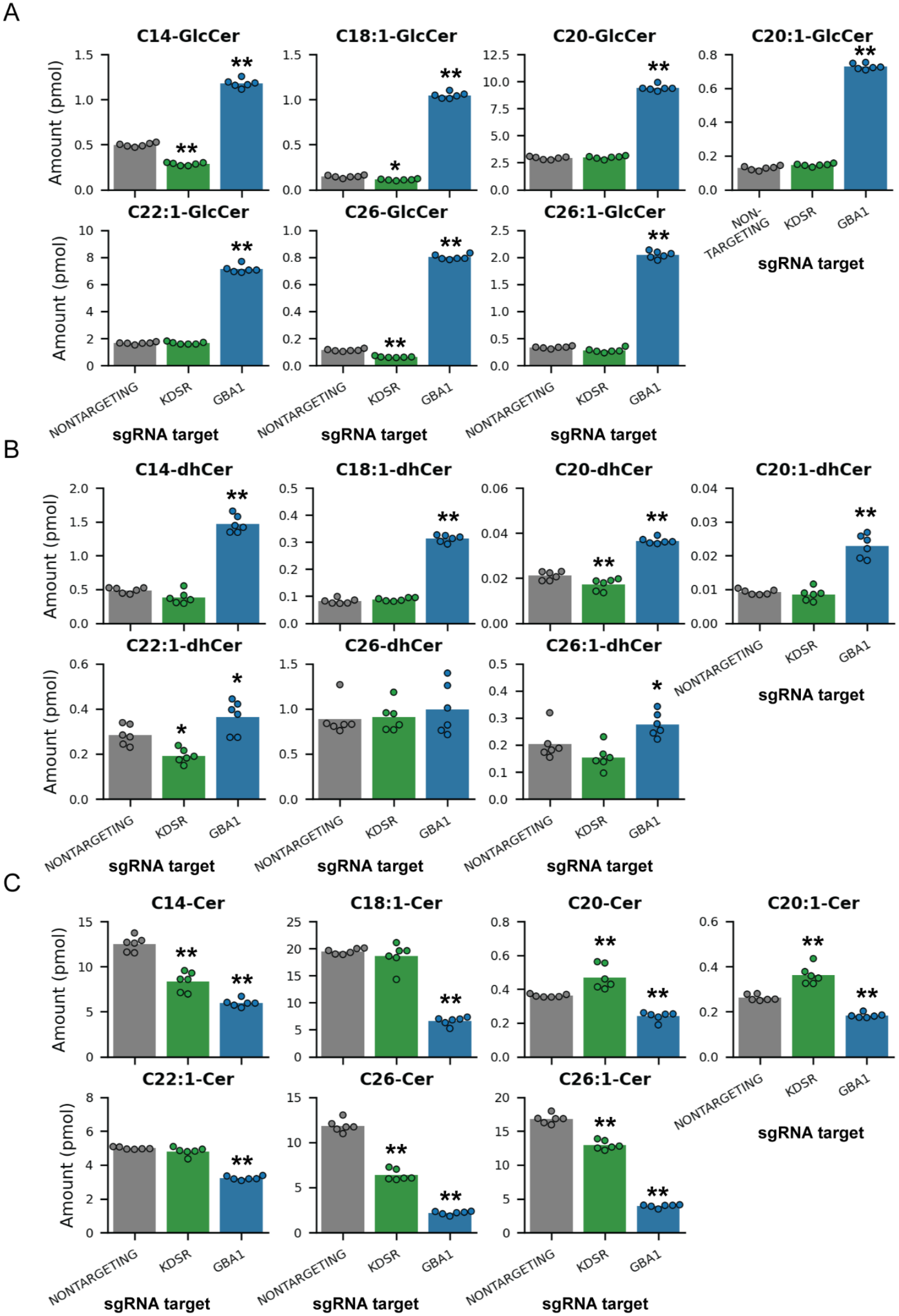
Levels of additional shingolipid species in clonal KDSR*-* and GCase-deficient SH-SY5Y cells. Sphingolipid levels for the indicated species of (**A**) glucosylceramide (GlcCer), (**B**) dihydroceramide (dhCer), and (**C**) ceramide (Cer) in clonal KDSR- and GCase-deficient SH-SY5Y cells. Data represent biological replicates (*n*=5-6 wells per cell line). See also Figure 6. \**p* < 0.05 and \*\**p* < 0.01 compared to nontargeting sgRNA cell samples using one-way ANOVA followed by Dunnett’s multiple comparisons test.

**Figure S9.**
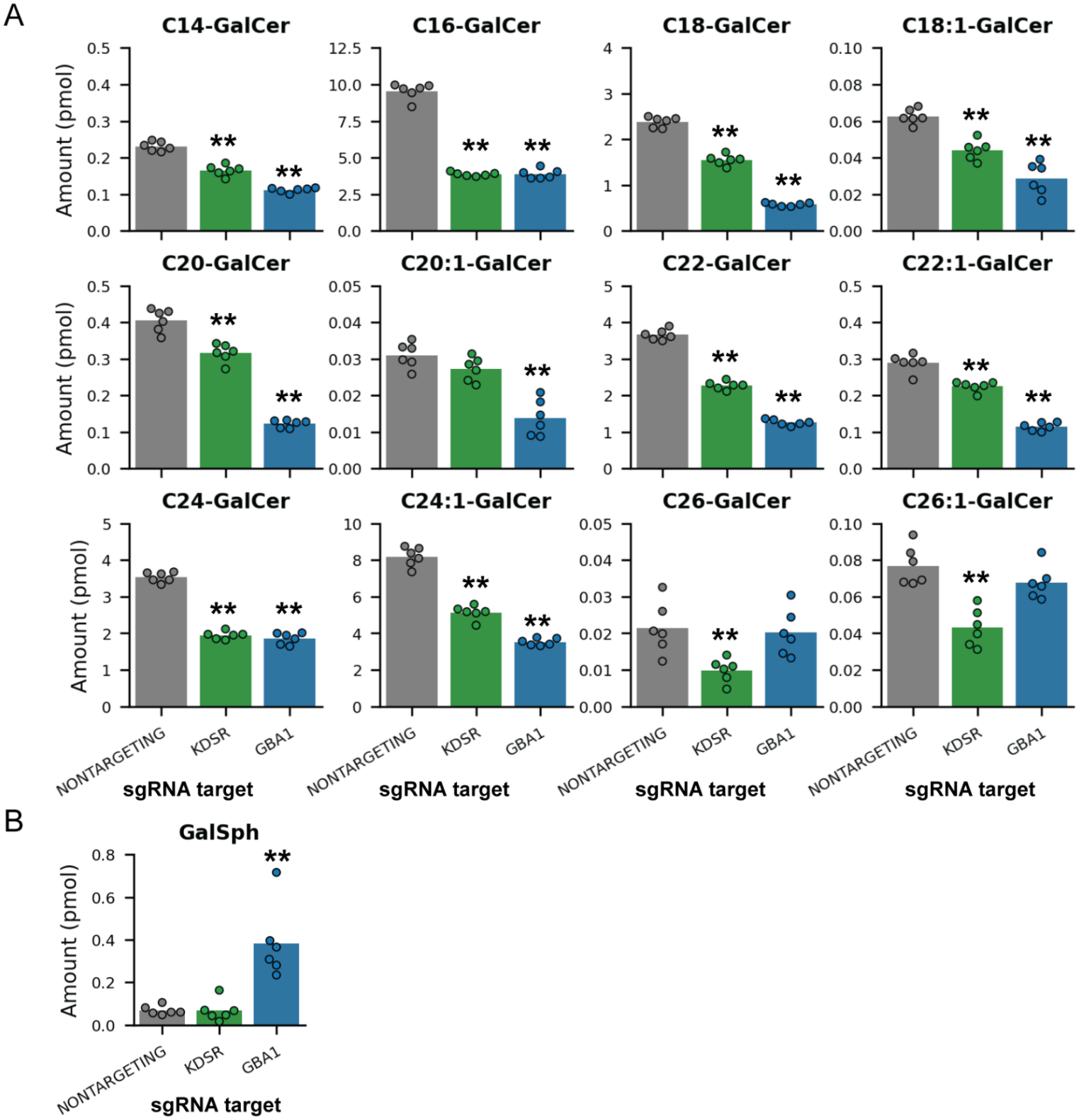
Galactosylceramide levels are decreased in clonal KDSR- and GCase-deficient SH-SY5Y cells. (**A**) Galactosylceramide (GalCer) and (**B**) galactosylsphingosine (GalSph) levels in clonal KDSR- and GCase-deficient SH-SY5Y cells. \*\**p* < 0.01 compared to nontargeting sgRNA cell samples using one-way ANOVA followed by Dunnett’s multiple comparisons test.

